# Whole-proteome coverage-weighted homology networks enable traceable viral lineage assignment and candidate novel taxa discovery

**DOI:** 10.64898/2026.11.28.769837

**Authors:** Haolong Xia, Wenguang Yuan, Yongfu Li, Sizhe Chen, Yuan Zhuang, Qi Su, Xuan Dong, Jingzhe Jiang

## Abstract

Metagenomic sequencing continues to reveal viral genomes beyond the coverage of existing reference taxonomies, yet most classification tools report what a genome resembles rather than whether it represents a biologically meaningful novel taxon. The mosaic nature of viral genomes also means that local protein sharing may not reflect genome-wide relatedness. We present ACVirus, a framework that aggregates protein-homology alignments across all predicted proteins of a query genome into a whole-proteome coverage (WPC) metric, normalized by total query protein length so that coding regions without reference matches contribute to genome-wide relatedness. WPC is used for taxon-specific confidence thresholds, known-lineage assignment, and construction of a three-source (Test–Database, Database–Database, and Test–Test) weighted homology network. Two-stage Leiden clustering, lowest common ancestor anchoring, and multidimensional novelty scoring then distinguish substructure within known lineages from candidate novel groups. ACVirus nearly reproduced ICTV VMR-MSL39 classifications (F1 = 0.999 for family/subfamily/genus and 0.976 at genus level), retained performance in cross-version evaluation (F1 = 0.979) and under simulated genome divergence, and in 306 reference-taxon holdout tests recovered parental anchors most consistently at genus and family levels while flagging most held-out taxa as candidate novel. In five aquatic viromes, ACVirus provided deeper lineage assignments and candidate novel clusters supported by cluster-enriched ORFs, phylogenetic analyses, and genome-architecture comparisons. Applied to IMG/VR v4, it achieved 92.5% classification coverage and increased genus-level annotation coverage 13-fold. ACVirus provides a scalable, traceable framework for moving viral classification from “what a genome resembles” toward testable assessment of “what it is.”

## Introduction

Viruses are the most abundant and diverse biological entities on Earth and contribute to global biogeochemical cycles, host-community regulation, and disease emergence and transmission^1^. Metagenomic, viromic and metatranscriptomic approaches have overcome the constraints of virus isolation and cultivation, revealing vast quantities of uncultivated “viral dark matter” in environments and hosts^2–11^. In IMG/VR v4, a representative public resource of uncultivated viral genomes, only 0.58% of genomes have genus-level annotations^7^. Genome discovery has outpaced cultivation, phenotypic characterization and formal nomenclature, leaving many genomes detectable but difficult to classify^12–18^. This gap raises a central question: how can the growing collection of unknown viral genomes be organized precisely into biologically meaningful taxa? Classification is more than label assignment; it provides a basis for connecting viral genetic diversity to evolutionary relationships, ecological distributions and potential functions. Accurately classifying viruses with low homology to known references and highly divergent genome architectures, while systematically identifying and defining entirely new viral taxa, has therefore become a central bottleneck in virome research^1,9,11,19–22^.

Existing automated tools use complementary strategies: VIRIDIC and Vclust compare whole-genome nucleotide similarity^23,24^; CAT/BAT^25^ classify genomes by aggregating open reading frame (ORF)-level lowest common ancestor (LCA) assignments; VPF-Class^26^ assigns taxonomy by voting across viral protein families; geNomad^27^ identifies and classifies sequences using marker viral-protein profiles; the vConTACT family^28–30^ constructs viral genome networks from shared genes; VITAP^31^ uses protein alignments and graph structures for hierarchical assignment and confidence assessment; and the PhaGCN family^32–34^ learns virus–virus relationships using graph convolutional networks. These tools have improved classification coverage of uncultivated viruses. In particular, vConTACT3 can hierarchically cluster uncharacterized genomes in some viral realms, whereas PhaGCN assigns them to “_like” groups linked to known taxa, illustrating the potential of network-based methods for organizing unknown viral groups.

Viral evolution is highly dynamic, and lineages differ markedly in evolutionary rates and patterns of gene gain and loss. Horizontal gene transfer (HGT), recombination and convergent evolution can give evolutionary relationships a network-like structure^11,35–37^. Because a few shared proteins may reflect local functional modules or horizontal transfer rather than genome-wide relatedness, dispersed homology signals should be assessed across the entire test genome. Classification evidence therefore depends not only on which proteins are matched but also on how much of the test genome those matches cover. Given this heterogeneity, a single global threshold, or a tree-based model built from a small number of genes, often cannot maintain consistent taxonomic resolution across viral lineages^29^.

We developed a framework grounded in the evolutionary properties of viral genomes. Because viral genomes are compact and highly coding^38,39^, projecting protein homology onto the genome scale captures overall relatedness more accurately than hit-weighted similarity (e.g., VITAP and geNomad) or shared-cluster networks (e.g., vConTACT and PhaGCN). Our design has three stages: whole-proteome coverage (WPC) quantifies relatedness; WPC-weighted networks identify groups; and LCA anchoring plus novelty scoring distinguish substructure within known lineages from candidate novel taxa. Whereas existing methods largely treat matching to a known taxon as the endpoint, we start from the evolutionary relationships encoded by the sequences and integrate homology evidence, known-lineage assignment and novelty assessment into a single workflow. The resulting framework, ACVirus, updates automatically with ICTV releases, scales to millions of genomes, and provides tools for interpretation. ACVirus moves classification from “what a genome resembles” to whether its cluster may represent a candidate novel taxon, while keeping the evidence traceable. ACVirus is available at https://github.com/xiahaolong/ACVirus.

## Results

### ACVirus overview and workflow

ACVirus uses WPC to integrate known-lineage assignment and candidate novel-group identification (Fig. 1). Its core modules construct the reference database (Create_db), assign known lineages (“Classify”) and identify candidate novel groups (“Identify”). Additional modules support visualization and biological interpretation of the resulting groups (see Methods).

**Fig. 1.**
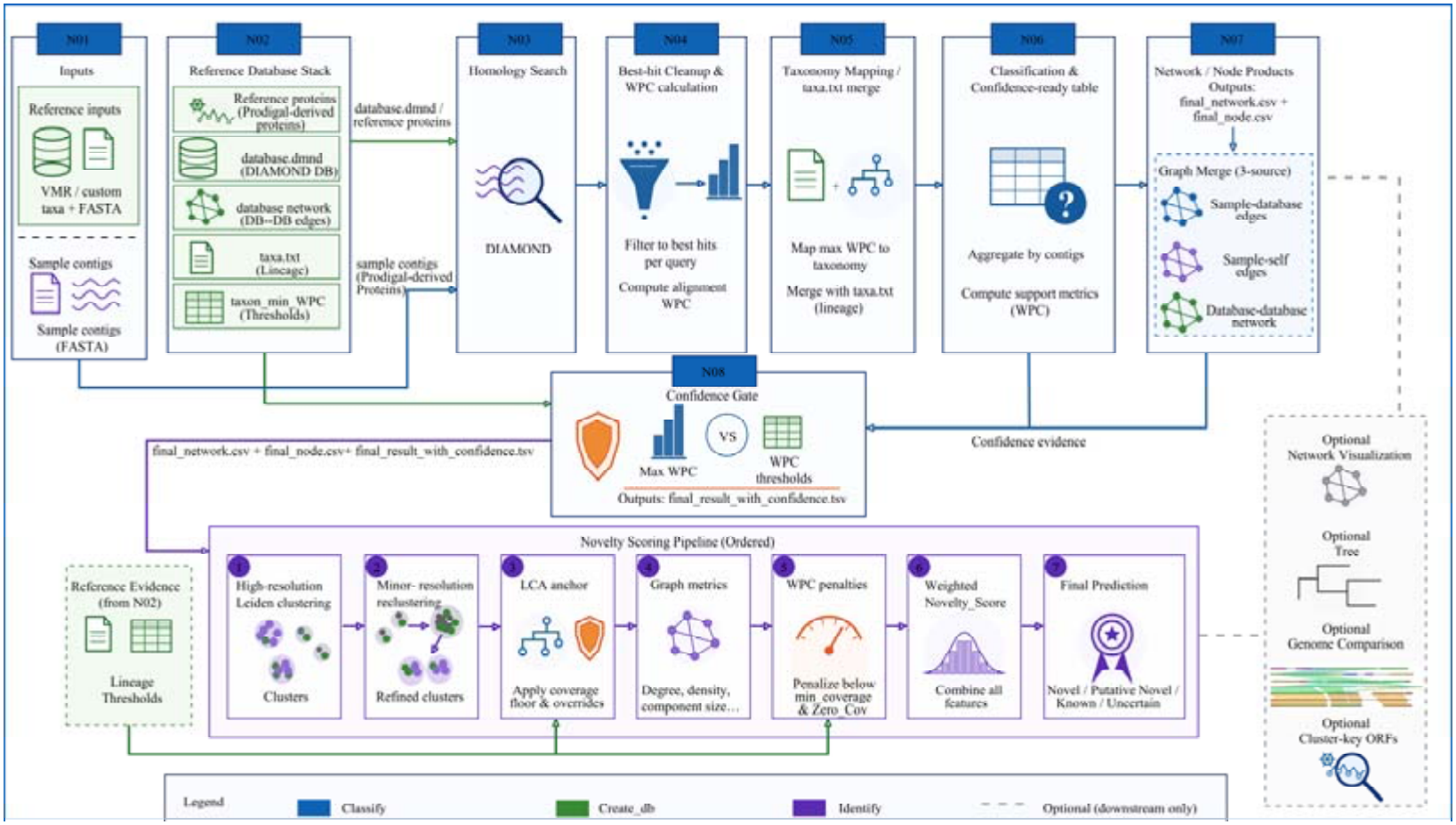
Overview and workflow of ACVirus. ACVirus comprises four components. The database-construction module generates an ACVirus database that can be updated with ICTV VMR-MSL or a user-defined reference set. “Classify” determines which known viral lineage is most similar to each input genome, and sequentially performs lineage assignment, classification-confidence assessment and network construction for viral genomes or contigs. “Identify” uses the “Classify” results to identify viral clusters and assess their novelty. The bioinformatic interpretability module supports interpretation of viral classification and novel-group identification through network graphs, phylogenetic trees, genome-structure comparisons and visualization, together with identification of important ORFs carried by candidate novel groups.

First, protein-level similarity can overemphasize local homology when the extent of sharing across the complete coding content is not considered. Dispersed protein-homology signals must be aggregated across the genome according to their effective alignment lengths to establish classification confidence (Supplementary Note 1). “Classify” implements this logic by aggregating the effective lengths of protein-homology alignments at the genome scale and calculating the WPC between each reference genome and the test genome, thereby assigning known lineages and classification confidence at successive taxonomic ranks. Second, we model genome-scale homology relationships as a weighted network. Unlike Classify, which assigns each test genome through its best reference match, Identify integrates Test–DB, DB–DB and Test–Test homology edges into a single WPC-weighted network. This allows test genomes lacking a direct reference match to be linked through test–test edges and assessed as part of a cluster. Two-stage Leiden clustering^40^ is then used to identify tightly connected viral clusters, whose shared genetic background and novelty are evaluated in subsequent steps. Third, community structure reflects how sequences aggregate, but on its own it cannot distinguish internal substructure within known groups from candidate novel groups outside current taxonomic boundaries. LCA anchoring and multidimensional novelty scoring address this problem. LCA anchoring provides a taxonomic reference for each candidate cluster and identifies its most stable evolutionary association with known lineages; the novelty score then evaluates whether the cluster crosses established taxonomic boundaries using within-cluster connectivity, reference coverage, anchor support and other relevant dimensions. ACVirus also provides interpretable network visualization, phylogenetic reconstruction, genome-structure comparison and candidate feature ORF mining, yielding independent clues for validating classification and novel-group assignments (Fig. 1).

### ACVirus maintains accurate and robust viral classification across multiple conditions

Known-lineage assignment, which first addresses “what a genome resembles”, provides the basis for ACVirus to establish LCA anchors and assess novelty. ACVirus showed strong classification performance in same-version benchmarks, across database versions and in simulated genome-mutation analyses (Fig. 2). In the ICTV VMR-MSL39 benchmark, the overall F1-score for the combined family/subfamily/genus (F/SF/G) classification reached 0.999, and the genus-level F1-score reached 0.976 (Fig. 2a). F1-scores for all six viral realms were close to or reached 1 (Fig. 2b), with correspondingly high Recall and Precision (Supplementary Fig. 3a,b), indicating that the overall advantage was not driven by a small number of viral groups. ACVirus also showed good overall efficiency in runtime and peak memory consumption (Supplementary Fig. 2).

**Fig. 2.**
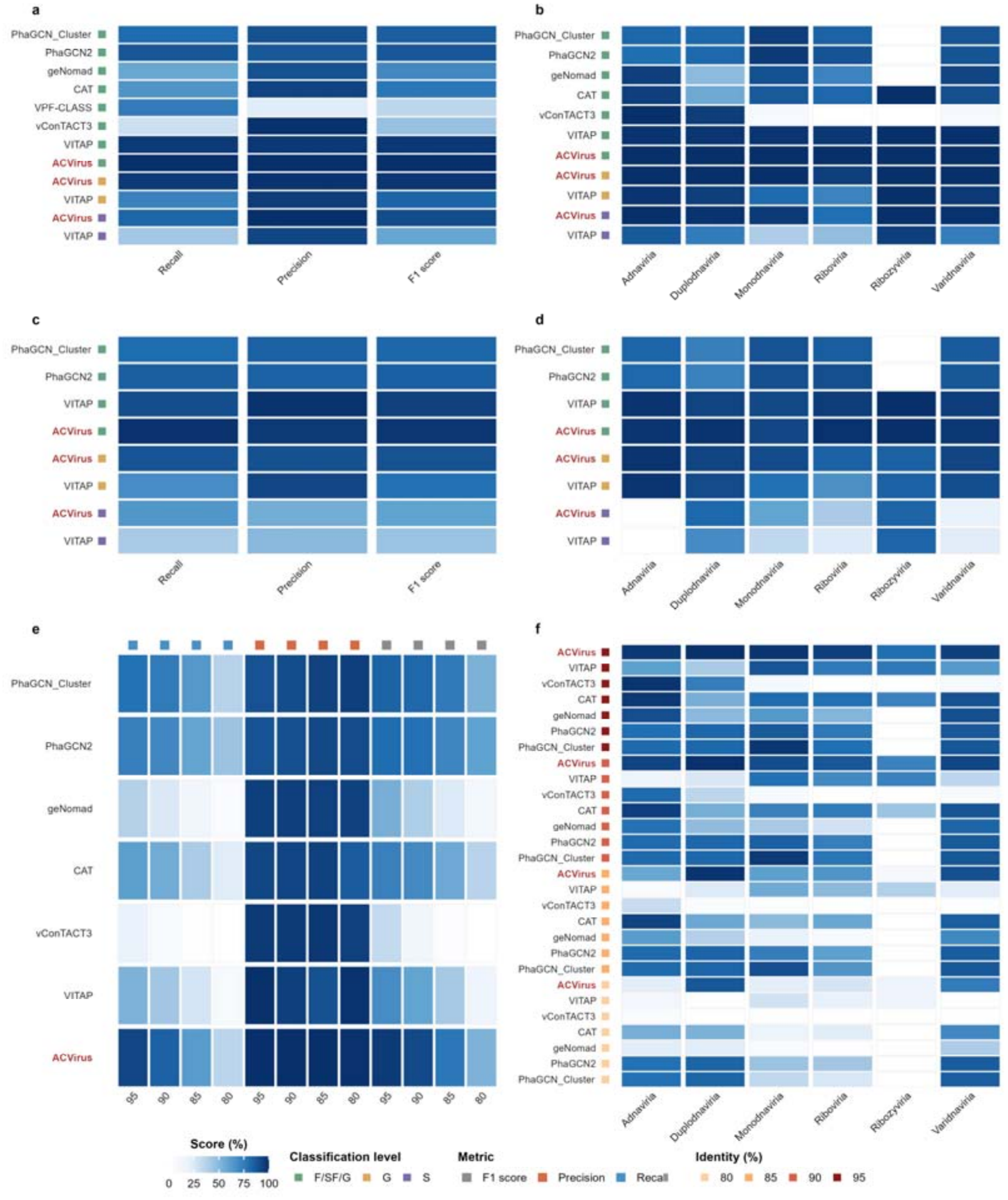
Overall classification performance and realm-stratified F1-scores of ACVirus under three evaluation conditions. a,b, same-version benchmark evaluation based on ICTV VMR-MSL39, showing overall Recall, Precision and F1-score and the F1-scores for individual viral realms, respectively. c,d, cross-version evaluation using VMR-MSL37 to construct the reference database and all VMR-MSL39 genomes for testing, with metrics arranged as in a,b. e,f, simulated sequence-divergence evaluation based on VMR-MSL39; e shows overall Recall, Precision and F1-score at mean genome similarities of 95%, 90%, 85% and 80%, and f shows the realm-stratified F1-scores of each tool under the corresponding conditions. The side colour blocks in a-d indicate the classification level: F/SF/G, combined family/subfamily/genus; G and S, genus and species, respectively. The top colour blocks in e indicate metric type, and the x-axis values denote mean genome similarity (%); the side colour blocks in f indicate similarity conditions. Because of differences in VPF-Class database coverage, only overall Recall, Precision and F1-score were compared.

**Fig. 3.**
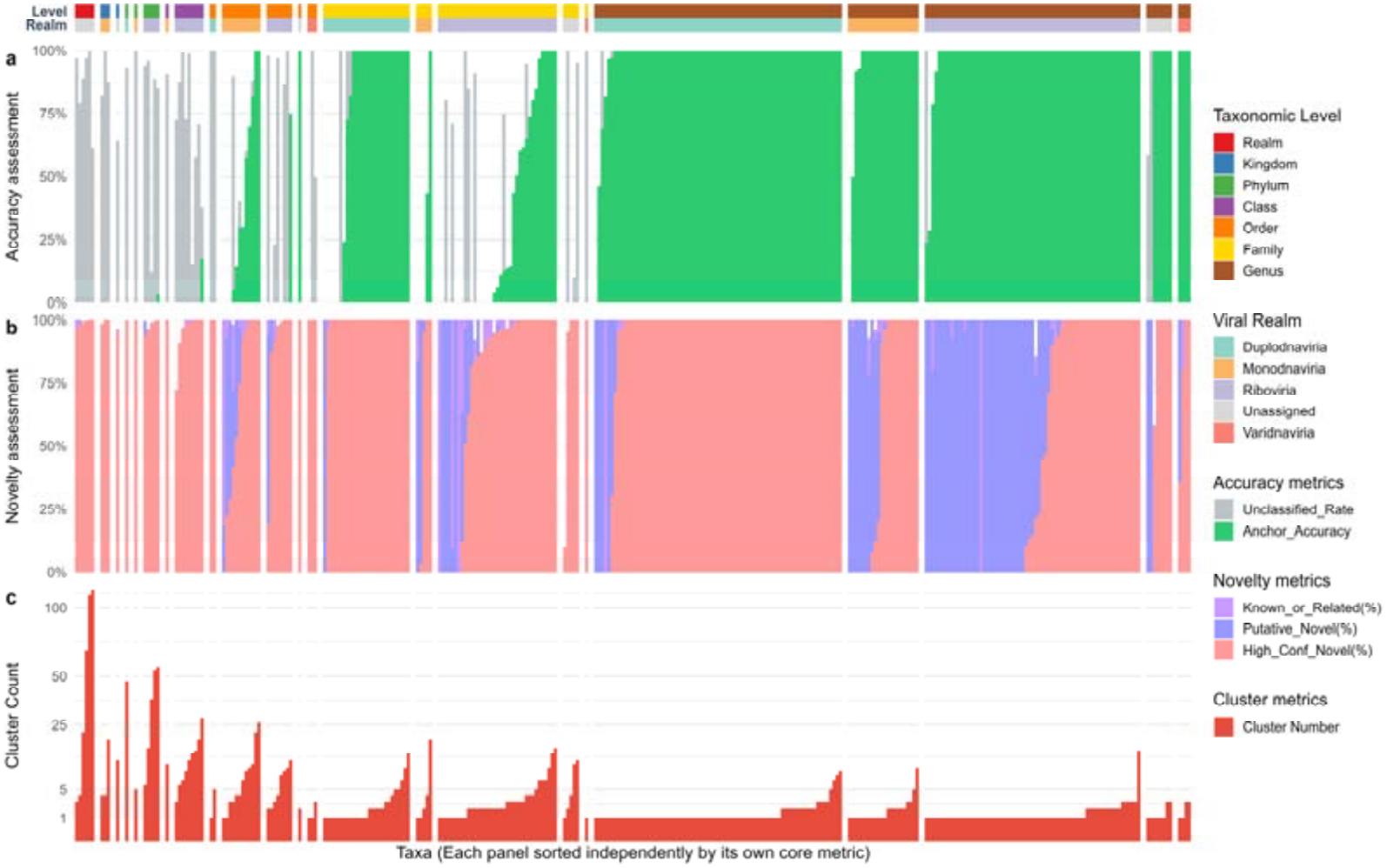
Identification of candidate novel groups after holdout of reference taxa from VMR-MSL39. Bars are grouped by holdout taxonomic level and realm and ordered in ascending order within each bar. a, Anchor_Accuracy and Unclassified_Rate; b, Known/related, Putative novel and High-confidence novel; c, the number of clusters generated by each holdout taxon.

In a cross-version evaluation using VMR-MSL37 to construct the reference database and VMR-MSL39 for testing, the overall ACVirus F1-score reached 0.979, exceeding the VITAP value of 0.945, while retaining an advantage at the genus and species levels (Fig. 2c). Under the F/SF/G condition, ACVirus achieved F1-scores above 0.92 in all six realms (Fig. 2d and Supplementary Fig. 3c,d), with *Monodnaviria* showing the lowest value. These results support the ability of ACVirus to retain classification performance across database versions. However, because the two versions contain shared genomes, this analysis is not equivalent to a strict open-set classification test.

ACVirus also showed strong robustness to genomes with moderate simulated divergence. At mean genome similarities of 95%, 90% and 85%, the overall F1-scores were 0.962, 0.914 and 0.772, respectively, the highest among the compared tools; at 80% similarity, its F1-score was slightly lower than that of the PhaGCN series (Fig. 2e). Overall Precision remained close to 1 under all four similarity conditions, indicating that the decline in F1-score was mainly associated with reduced Recall (Fig. 2e). Realm-level analysis further showed that at 85% similarity, Recall declined markedly for Ribozyviria, to 4.8%, whereas it remained 96.6% for Duplodnaviria, indicating lineage-specific differences in robustness (Fig. 2f and Supplementary Fig. 3e,f). Furthermore, we evaluated ACVirus using the curated dataset released for the ICTV Computational Virus Taxonomy Challenge (https://ictv-vbeg.github.io/ICTV-TaxonomyChallenge/). Using the evaluation metrics adopted in this study, ACVirus achieved a recall of 94.96% and a genus-level precision of 77.73% on the VMR and Expert datasets, while its recall on the MGnify dataset reached 54.78%.

Together, these results demonstrate the strong performance of ACVirus across standard benchmarks, cross-version evaluations, simulations involving moderate levels of genomic divergence, and the ICTV Computational Virus Taxonomy Challenge dataset. Collectively, these findings provide a solid foundation for shifting the focus from asking “what a genome resembles” to asking “what it is.” Detailed taxonomic assignments for individual viruses are provided in Table S1.

### *De novo* identification and validation of novel viral taxa

Accurate recovery of known classifications does not fully reflect the ability of a viral-classification method to identify unknown lineages when references are missing. The VMR-MSL39 genome-similarity network generated by ACVirus showed that many known viral families contain multiple tightly connected subclusters (Supplementary Fig. 4). To test whether “Identify” could detect missing clusters and assign their novelty, we sequentially removed complete taxonomic units at each rank from the ICTV reference database and evaluated whether ACVirus could recover their classification background and candidate novelty after the reference network had been removed. The experiment yielded 306 holdout units, including 6 realms, 4 kingdoms, 7 phyla, 10 classes, 26 orders, 75 families and 178 genera (Fig. 3 and Supplementary Table 2).

**Fig. 4.**
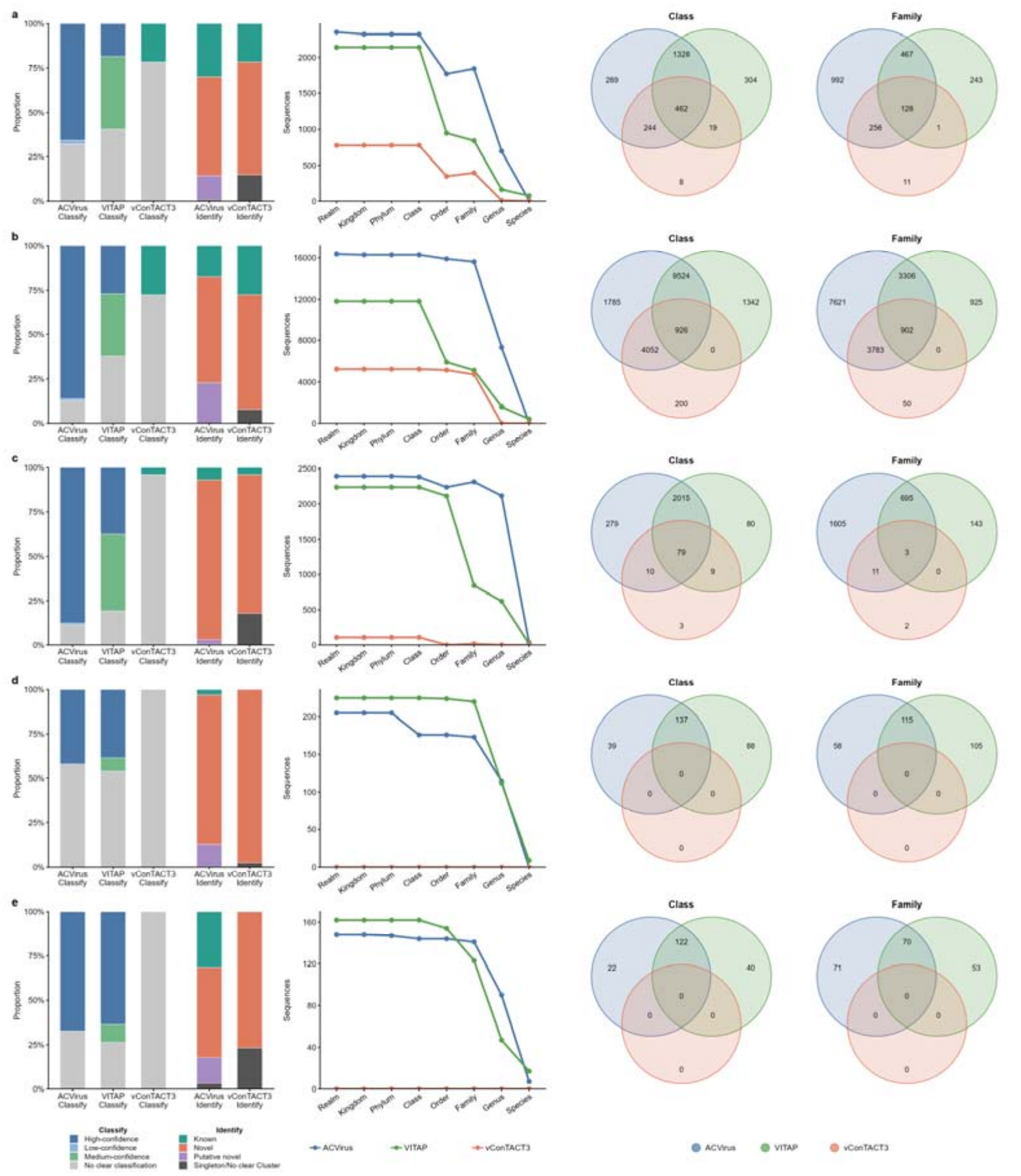
Evaluation of viral classification in five real-world virome datasets. a, DOV^45^; b, QX; c, SH; d, LC^46^; e, JQ^47^. From left to right, the columns show the composition of result states, classification depth from realm to species, Venn diagrams of class-label concordance and Venn diagrams of family-label concordance. In vConTACT3 Identify, Novel denotes a result predicted as default at the vConTACT3 realm level, which provides only hierarchical clustering relationships without ICTV-anchored classification.

We first examined whether the parental taxon could be recovered after withholding the target taxon. Anchor_Accuracy exceeded 90% for 167/178 genus-level units, 25/75 family-level units and 3/26 order-level units (Fig. 3a). Anchor_Accuracy was 100% for the order-level taxa *Crassvirales, Recrevirales* and *Ringavirales*. By contrast, only 1/10 class-level and 1/7 phylum-level units had non-zero Anchor_Accuracy, and none of the kingdom- or realm-level holdout units received a correct anchor. Units with an Unclassified_Rate above 50% included 6/6 realms, 4/4 kingdoms, 6/7 phyla, 8/10 classes, 9/26 orders, 10/75 families and 3/178 genera. This clear rank gradient indicates that the higher-level background is more readily recovered when lower-rank groups (genus or family) are removed, whereas removing lineages at class level or above substantially weakens anchoring (Fig. 3a). Together with Fig. 2 and Supplementary Fig. 3, this rank gradient (Supplementary Note 2 and Supplementary Fig. 5) indicates that genome type and evolutionary heterogeneity among realms affect the overall detection rate and confidence stratification of holdout groups, supporting the premise set out in the Introduction. Despite the difficulty of recovering higher-level anchors, novelty signals were detected in most holdout units. The proportion classified as High-confidence novel exceeded 90% in 216/306 holdout units and reached 287 units when Putative novel calls were included (Fig. 3b).

**Fig. 5.**
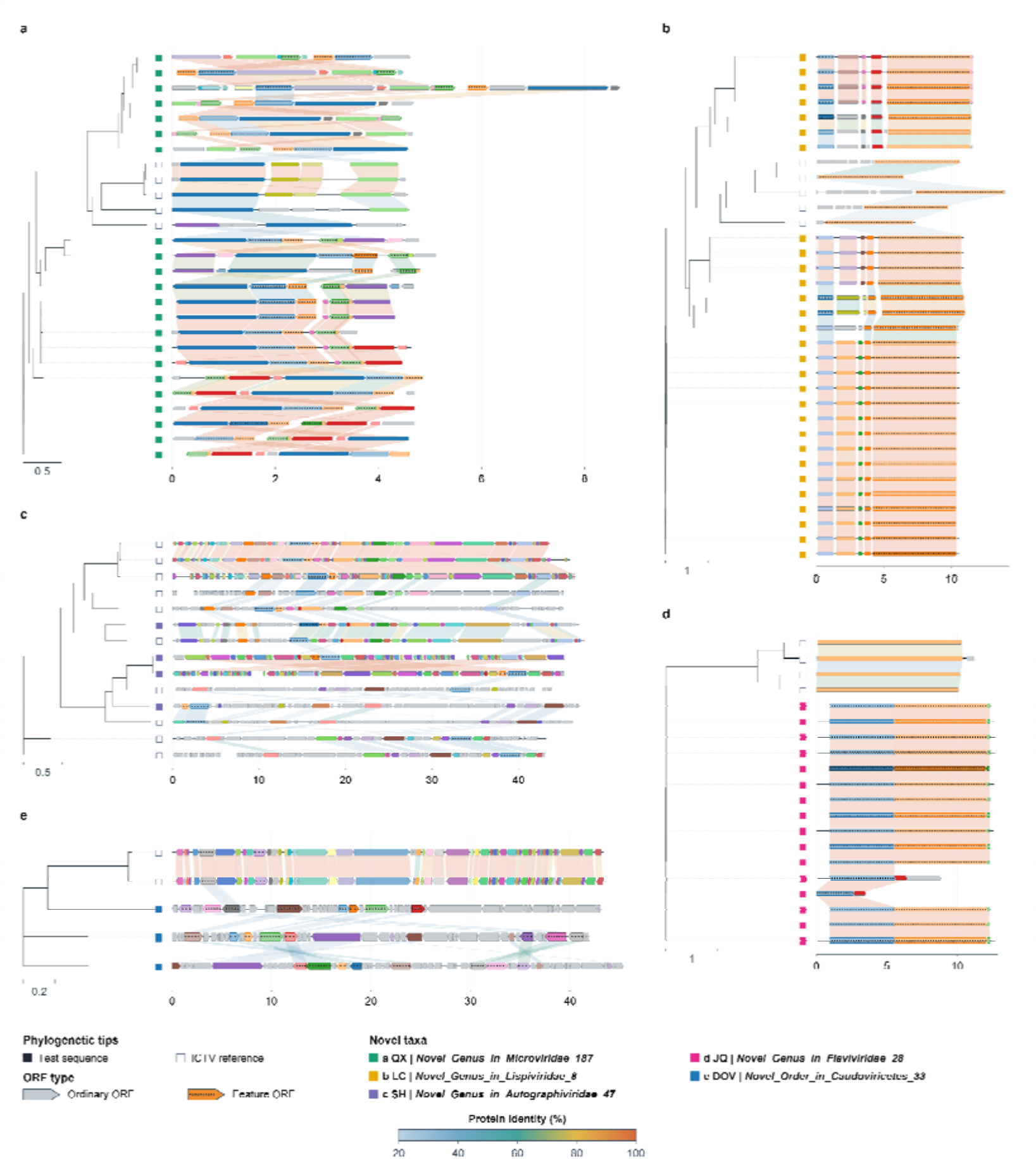
Phylogenetic trees and comparative genome architectures of five clusters harbouring candidate feature ORFs across the five virome datasets (DOV^45^, QX, SH, LC^46^ and JQ^47^). In the phylogenetic trees, filled coloured boxes denote test genomes from the corresponding dataset and open boxes denote ICTV reference genomes; colours distinguish clusters. In the genome-structure diagrams, arrows denote ORFs, arrows marked with “…” denote candidate feature ORFs, darker arrows denote representative candidate ORFs, light bands denote homologous relationships between adjacent genomes and colour gradients indicate amino-acid sequence identity (Protein identity, %). Scale bars indicate phylogenetic distance and genome position (kb), respectively.

Finally, network clustering resolved the number of internal structures within the removed lineages (Fig. 3c). Notably, ACVirus broadly reproduced the ICTV genus-level holdouts: only 36 of 178 genus-level holdout units formed multiple clusters while retaining an accurate anchor. Independent phylogenetic examination of these genera using ViPTree^41^ showed that the cluster boundaries generally corresponded to major phylogenetic branches, supporting the presence of multiple intra-genus clusters (Supplementary Fig. 6 and Supplementary Fig. 7) and suggesting that some genus assignments in VMR-MSL39 could be further subdivided. For example, ACVirus divided *Cytorhabdovirus* in VMR-MSL39 into three additional clusters, whereas the updated VMR-MSL40 separated *Cytorhabdovirus* into three independent genera, *Alphacytorhabdovirus, Betacytorhabdovirus* and *Gammacytorhabdovirus*. The separation of *Alphacytorhabdovirus* and *Betacytorhabdovirus* was broadly consistent with the ACVirus clustering result (Supplementary Table 3). In addition, at least one subcluster in *Ampelovirus*^42^, *Anayavirus*^43^, *Fromanvirus*^43^ and *Betabaculovirus*^44^ corresponded to the classification scheme reported in related studies.

**Fig. 6.**
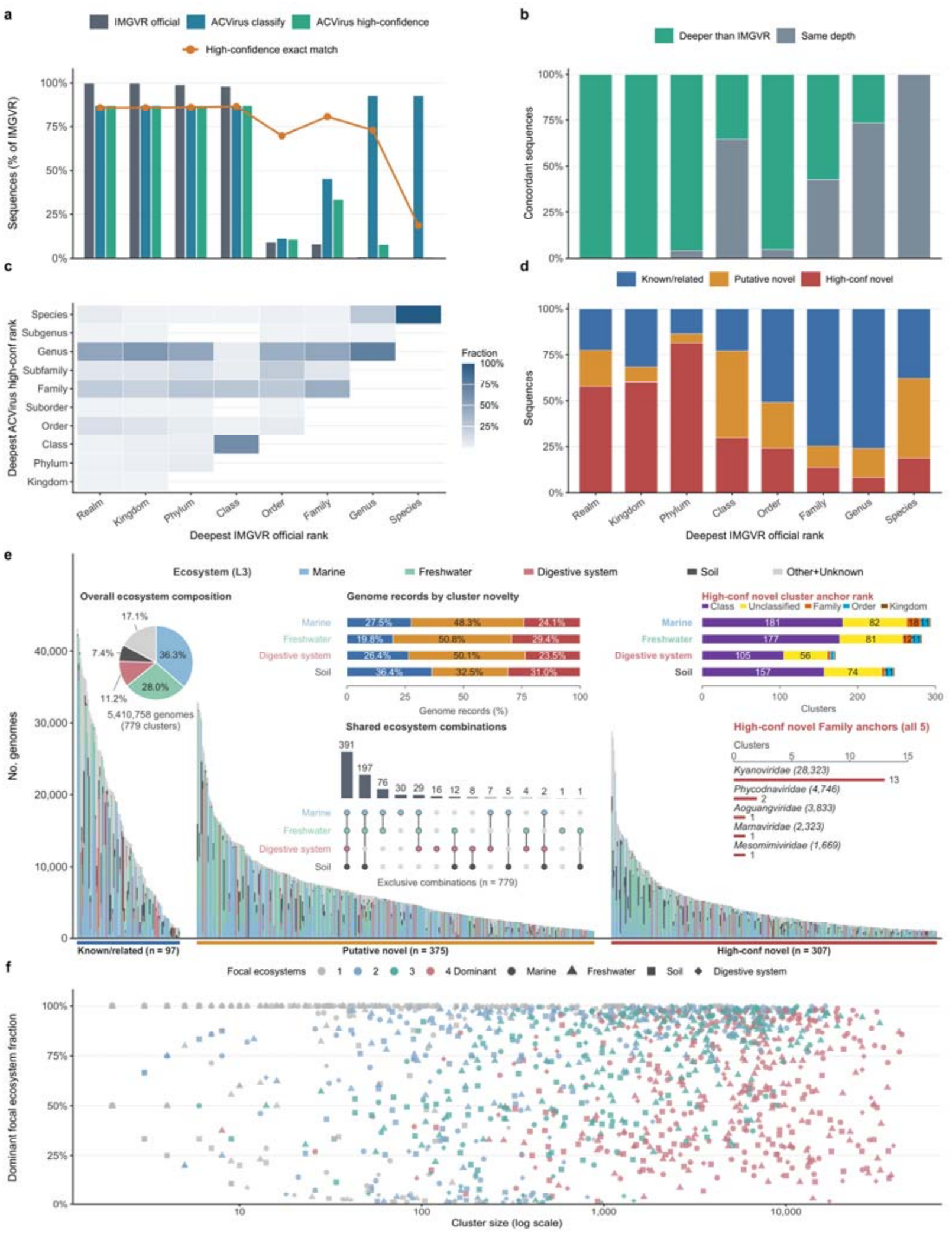
Classification and ecological distribution of IMG/VR v4 records by ACVirus. a, classification coverage and High-confidence exact matches. b,c, relationships between ACVirus assignments and native IMG/VR classification depth, shown as a bar plot and heat map, respectively. d, identify verdicts stratified by the deepest native rank. e, the 779 viral clusters containing more than 1,000 genomes, grouped by novelty and ordered by cluster size. Pie charts and stacked plots summarize ecological-source composition across novelty groups, and the UpSet plot shows combinations of four ecological sources within clusters. The right panel shows anchor-rank distributions for High-confidence novel clusters by ecological source and the numbers of genomes and clusters corresponding to five family anchors. f, scatter plot of 1,705 L3 ecological-source clusters.

After removal of each target taxon from the reference network, “Identify” flagged genomes from most held-out taxa as candidate novel taxa. Accurate parental anchoring was most consistently observed for genus-level holdouts. By combining cluster novelty, anchor classification and cluster ID, ACVirus can further propose rank-specific names for candidate novel groups, such as *Novel_Genus_in_Smacoviridae_8*. This extends the classification task from determining “what a genome resembles” to determining “what it is”.

### Real-world data reveal candidate lineages with distinctive genetic features

Previous studies found that the proportion of unclassified viruses in global marine virome datasets^5^ was much higher than that in human gut virome data^8^, suggesting that marine environments contain many potentially unclassified viruses and are therefore well suited for evaluating ACVirus. On this basis, and drawing on our group’s long-standing work on marine viruses, we selected five aquatic invertebrate virome datasets to evaluate ACVirus under realistic conditions. These comprised three metagenomic datasets from the Dataset of Oyster Virome (DOV)^45^, Scylla paramamosain (QX; unpublished data) and coral (SH; unpublished data), and two metatranscriptomic datasets from brine shrimp (LC)^46^ and crustaceans (JQ)^47^.

Across the five datasets, 42.0-87.6% of viral genomes were assigned as High-confidence for at least one taxonomic rank by ACVirus, and only 1.24% received Low-confidence calls at all ranks (Fig. 4 and Supplementary Table 4). VITAP assigned 46.1-80.7% of viral genomes to Medium-confidence or higher, whereas the Known classification coverage of vConTACT3 was only 0-27.6%. Moreover, ACVirus maintained a high proportion of High-confidence assignments while outperforming other tools by a wide margin in classification depth across all ranks from realm to genus in the three metagenomic datasets (Fig. 4).

Comparison across tools showed overall high concordance between ACVirus and VITAP. Compared with VITAP, ACVirus shared more classification labels with vConTACT3, providing additional support for the reliability of its predictions. In four of the five datasets, ACVirus produced more specific family-level labels, providing additional lineage assignments alongside shared classifications (Fig. 4). In the novelty assessment, the proportions of genomes classified as High-confidence novel, Putative novel and Known were 50.9-90.2%, 2.6-22.7% and 3.1-31.4%, respectively, including 254 High-confidence novel and 84 Putative novel clusters (Fig. 4 and Supplementary Table 5). By comparison, vConTACT3 classified 63.5-97.5% of genomes as Novel, but these Novel clusters were not linked to the reference database (Fig. 4 and Supplementary Table 4), making it difficult to determine “what they are”.

To assess whether ACVirus clusters possess clear biological significance, we further examined the coding features shared among genomes within candidate clusters. The ACVirus architecture enables the findORF module to construct complete ORF homology families and select candidate feature ORFs that are widespread within a candidate cluster but rarely detected in the reference set. We obtained 39, 33, 2, 7 and 10 candidate feature ORF families from the five datasets, respectively (Supplementary Table 6), and analysed eight representative High-confidence novel clusters in detail. These candidate feature ORF families occurred in 86.96-100% of test-sequence members within the cluster, but were detected in only 0-8.52% of the corresponding ICTV reference sets. Phylogenetic and genome architecture analyses using the ACVirus modules further showed that test genomes formed distinct branches from the reference genomes, with feature ORFs stably present in the test-sequence branches but absent or rare in the corresponding reference branches. These clusters were designated as candidate novel genera within *Microviridae* (Fig. 5a), *Lispiviridae* (Fig. 5b), *Autographiviridae* (Fig. 5c), *Flaviviridae* (Fig. 5d), *Tombusviridae* (Supplementary Fig. 8a,b) and *Vilyaviridae* (Supplementary Fig. 8c), and as a candidate novel order within *Caudoviricetes* (Fig. 5e). These results support a shared genetic background among test members of candidate clusters identified by ACVirus and provide further biological support for determining “what they are”. Although findORF also detected signals of HGT across clusters in some datasets, manual inspection indicated that these signals were insufficient to confirm genuine horizontal gene-transfer events (Supplementary Table 7).

Across the five real-world virome datasets, ACVirus not only provided more detailed lineage assignments but also identified 254 High-confidence candidate novel groups. Phylogenetic and comparative-genomic validation of eight representative clusters showed that the method advances viral-sequence analysis from determining “what a genome resembles” to assessing “what it is”.

### Lineage resolution of IMG/VR v4 by ACVirus

The real-world datasets supported the performance of ACVirus on datasets of conventional size. We therefore extended the analysis to IMG/VR v4 to test the applicability of this framework to million-scale viral resources. Among 5,576,197 IMG/VR v4 records, “Classify” produced a classification for 92.5% of records, and 87.3% reached High-confidence classification (Fig. 6a and Supplementary Fig. 9a). From realm to class, High-confidence classification coverage was approximately 86.7-86.8%, with exact-match rates relative to the IMG/VR classifications of 85.7-86.5%. At lower ranks, ACVirus resolved 7.54% and 0.45% of genomes to genus and species, respectively, representing 13-fold and 3.75-fold increases over the corresponding IMG/VR native annotations (Fig. 6a). Among records whose IMG/VR annotation reached only realm to order, ACVirus assigned a deeper High-confidence rank to 57.3% at family and 26.1% at genus; overall, >95% of records concordant at the higher rank received a deeper assignment (Fig. 6b); most genomes with higher-rank labels were thereby advanced to family or genus (Fig. 6c).

“Identify” further organized IMG/VR into 2,321 clusters, with an output rate of 99.99%, and assigned an LCA-anchor verdict to 90.9% of genomes (Supplementary Fig. 9a). Anchor accuracy ranged from 100% to 86.7% (Supplementary Fig. 9e), and 79.2% of clusters were anchored to the class level (Supplementary Fig. 9d). For novelty assignment, 1,348 clusters were classified as High-confidence novel and 593 as Putative novel, giving a combined novelty-cluster proportion of 83.6% (Supplementary Table 8). At the genome level, novel genomes accounted for 70.8% (Supplementary Fig. 9b), and most sequences received only higher-level taxonomic annotations in IMG/VR (Fig. 6d), highlighting the value of extending classification for IMG/VR viral data.

By ecological origin, Aquatic sources accounted for 68.1% of IMG/VR v4 records, with Marine and Freshwater contributing 36.1% and 27.7%, respectively (Supplementary Fig. 9c). These viral sequences also showed greater novelty and more shared clusters, indicating the substantial diversity potential of viruses from aquatic sources (Fig. 6e). A total of 1,125 clusters (65.98%) contained sequences from at least two of the focal ecological sources, and 451 included Marine, Freshwater, Soil and Digestive system records simultaneously, providing further evidence that viruses can occur across ecological environments (Fig. 6f).

Together, these results show that ACVirus scales known-lineage assignment and candidate-novelty screening to million-genome viral resources. While maintaining high concordance with established higher-rank annotations, it provides deeper taxonomic references for numerous records and identifies candidate groups across diverse ecological sources.

## Discussion

By integrating WPC, ACVirus places known-lineage classification and candidate novel-taxon identification within a single evidence framework. Across the ICTV benchmark, cross-version evaluation, mutation-stress tests, reference-taxon holdouts, real sequencing datasets and IMG/VR v4, this framework moved classification from determining “what a genome resembles” toward assessing “what it is”.

The ACVirus algorithm accounts for the contribution of coding regions that lack detectable homology support. In a comparison of 105 complete phage genomes, Rohwer and Edwards found that a few shared proteins could make genomes with otherwise highly divergent compositions appear closely related; penalizing unshared ORFs produced groupings that better matched biological knowledge^48^. Homology matches therefore need to be interpreted in the context of the complete coding composition of the genome. ACVirus normalizes effective homology evidence by the total protein length of the test sequence, so that coding content without a reference match is incorporated at the genome scale: when shared evidence is unchanged, adding such content lowers the WPC for that reference and thus reduces support for assigning the genome to it. CheckV frequently reports contigs substantially longer than the expected genome length, which may carry genes absent from reference genomes^49^. ORFs that are rare in the reference set but repeatedly retained in test sequences within a cluster, together with similar genome architectures, can also provide evidence for group comparisons. Using the test genome as the denominator helps identify compositional differences that are not represented in reference viruses, making the ACVirus framework consistent with the mosaicism of viral genomes^11,50,51^.

HGT, recombination and gene gain or loss mean that viral evolutionary relationships cannot always be represented adequately by a single tree^11,35–37,52,53^. Genome mosaicism can therefore produce network groups that share gene content. In a comparison of 627 mycobacteriophages infecting the same host strain, Pope et al. found that recognizable genome clusters coexisted with extensive gene sharing across clusters, forming an uneven genetic continuum^54^. Other studies have likewise shown that broadly connected gene-sharing networks retain clear hierarchical modularity^55^, yielding group structures that correspond to and complement viral taxonomy^28–30^. These observations indicate that genetic links between groups do not eliminate recognizable shared composition within groups, and that a single taxonomic name need not encompass all internal variation. For groups with a clear parental taxonomic position, ACVirus therefore combines cluster novelty, anchor classification and cluster identity to propose candidate group names for further testing. Its identification of holdout genera broadly matched the genus-level classifications of the ICTV while revealing internal structures not captured by current genus assignments, which may inform the construction of subgenera (Supplementary Figs. 6 and 7). Alternatively, mirroring ongoing ICTV revisions, as new sequences are continually added, related groups may be elevated to a higher taxonomic rank or subdivided into distinct genera designated with prefixes such as *Alpha-* and *Beta-*^56,57^.

The ICTV Bacterial and Archaeal Viruses Subcommittee (BAVS) uses 95% average nucleotide identity (ANI) as a species demarcation criterion^58^, and metagenomic virome studies widely use the same threshold to define approximately species-level viral operational taxonomic units (vOTUs)^9,22^. Species-level High-confidence thresholds are stringent and sensitive to small changes (Supplementary Fig. 1a,b), so minor differences may be called novel species. ACVirus readily detects these changes and reports species-level novelty. However, this study aims to organize unknown viruses in metagenomic datasets into biologically meaningful units rather than to catalogue large numbers of functionally similar novel species. ACVirus therefore focuses its group-level identification on the genus level and above.

Current viromic analyses still rely to some extent on known taxonomic lineages, and vast amounts of “viral dark matter” lacking clear taxonomic assignments remain insufficiently characterized. These unknown viruses may contain extensive genetic diversity, distinctive functional genes and important ecological and evolutionary information. Because the three-source homology-weighted network constructed by ACVirus retains edges between test sequences, sequences that cannot be linked directly to a reference can still acquire indirect connections. In the real datasets and IMG/VR v4, the output rate of “Identify” exceeded that of “Classify”, providing candidate units for further analysis among genomes lacking direct reference matches (Fig. 4 and Supplementary Fig. 9a). The findORF function further links within-cluster retention of test sequences, detection in the reference set and genome architecture, supporting the identification of novel viral groups (Fig. 5). Structure-guided studies identified cyclic GMP–AMP (cGAMP) hydrolysis by a fowlpox virus protein^59^ and inhibition of bacterial immune systems by phage proteins^60^. These studies suggest that a taxonomic context can narrow the candidate space for research on modular viral evolution and mechanisms: ORFs repeatedly retained in non-redundant members, located within stable gene neighbourhoods and differentiated from close relatives should be prioritized for structural, expression and functional testing. Candidate groups in the real datasets analysed here were further supported by phylogenetic and comparative-genomic analyses (Fig. 5). In crustacean RNA viruses, using VMR-MSL39 as the reference background, we detected a candidate novel genus in *Flaviviridae* (Fig. 5d). This finding is consistent with our previous study, in which the virus was identified as a novel *Flaviviridae* virus associated with precocious puberty in giant freshwater prawn^61^.

In summary, ACVirus provides a traceable comparative context for uncultivated viral diversity, linking group discovery to functional, ecological and evolutionary research. As metagenomic sequencing continues to reveal viral diversity far beyond the boundaries of current taxonomies, the ability to distinguish known from potentially novel lineages should help move viral classification from reference-dependent genome matching toward structured exploration of the virosphere.

## Methods

### Task definition and overall architecture of ACVirus

ACVirus assigns viral contigs or genomes to known lineages and identifies candidate novel taxa. Inputs are query nucleotide genomes, a reference-virus database and its lineage annotations; outputs include known taxonomic assignments, classification confidence, a WPC-weighted network, Leiden clustering results, the LCA anchor and a novelty verdict. ACVirus aggregates ORF-level protein-homology evidence to the contig or genome scale and evaluates relationships between genomes using the overall WPC across all ORFs. The workflow comprises the Create_db, “Classify”, “Identify”, Draw, findORF and Tree modules. “Classify” assigns known lineages and generates the network, whereas “Identify” calls candidate novel taxa from network topology and WPC.

### Protein-homology search, evidence aggregation and known-lineage assignment

During classification, proteins are first predicted from query nucleotide genomes using Prodigal^62^ in meta mode; these inputs are referred to as contigs below. The predicted proteins are then aligned to the reference-protein database using DIAMOND^63^ BLASTp (--evalue 0.00001). After query proteins are grouped by their source contig, ACVirus performs best-hit filtering on multiple hits between the same query contig and reference protein: the hit with the higher amino-acid sequence identity is retained; if identity is equal, the longer alignment and then the lower mismatch count are selected.

For test genome *i* and reference genome *j*, let *L*_*i*_ denote the total length of proteins predicted from the test genome, *H*_*ij*_ the set of retained alignments after best-hit filtering, *l*_*h*_ = |*qend*_*h*_ − *qstart*_*h*_| + 1, and *m*_*h*_ the number of mismatches:

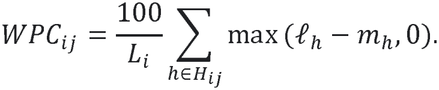

This implementation directly sums the effective lengths of retained alignments. For each contig, ACVirus first selects, among references with a WPC of 90–100%, the reference with the highest WPC as the classification candidate; if none falls within this range, it selects the reference with the highest WPC from the full reference set. Max_WPC used for known-lineage assignment is truncated at 100%. WPC represents the proportion of shared evolutionary signal between the target genome and a taxon at the whole-proteome level, rather than local similarity in a small number of proteins. The classification results are then merged with the reference lineage to obtain candidate assignments for each test genome across all taxonomic ranks.

### Classification-confidence assessment and construction of the three-source homology WPC-weighted network

VITAP uses the lowest score among all members within a taxon that satisfy its consistency criteria as the threshold. Following a similar strategy, ACVirus calculates WPC between reference nodes within each taxon in the reference database and records, at each taxonomic rank, the minimum observable WPC for that taxon as the confidence threshold. Let *r* denote the taxonomic rank, *t* the taxon, *D*_r,t_ the set of database nodes belonging to *t*, and *E*_*D*_ the set of within-database edges; the dynamic threshold is defined as:

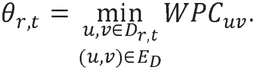

ACVirus compares the Max_WPC of each contig with the taxon-specific Min_WPC of its candidate taxon. If *WPC*_*i*_ ≥ *θ*_*r,t*_ > 0, the corresponding rank is labelled High-confidence; otherwise, it is labelled low-confidence.

ACVirus aggregates WPC between genomes from ORF protein alignments and uses WPC as the edge weight to build a homology network with three edge types: Test–DB, DB–DB and Test–Test. Test–DB edges are derived from aggregated WPC between query and reference genomes; DB–DB edges are derived from the internal database network and connect pairs of reference nodes that are both hit by the current test sequences; Test–Test edges are derived from aggregated WPC between test genomes. Bidirectional or duplicate records for the same genome pair are merged into one undirected edge, with the maximum WPC used as the edge weight. Self-edges of genome nodes are removed for all three edge types. Test sequences that have a known-lineage assignment from “Classify” but no network-cluster assignment are retained as independent single-sequence clusters in the subsequent identification step.

### Two-stage Leiden clustering, LCA anchoring and candidate novel group identification

The “Identify” module performs two-stage Leiden clustering on the WPC-weighted network. In the first stage, the main graph is clustered using the Reichardt-Bornholdt Potts model^64^ with WPC as the edge weight and a high-resolution parameter of 10. The default minimum cluster size is 3. Clusters smaller than this threshold are reassembled with their associated database nodes into a subgraph and subjected to a second Leiden clustering at the default low-resolution parameter of 1.

Let *T*_*c*_ be the set of test genomes in cluster *c, D*_*c*_ the set of database nodes in cluster *c* and *D* the set of all database nodes. For each test node *i*, ACVirus records its maximum WPC connection to a database node:

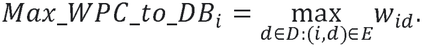

If no database neighbour is present, this value is set to 0. Zero_WPC for cluster *c* is defined as:

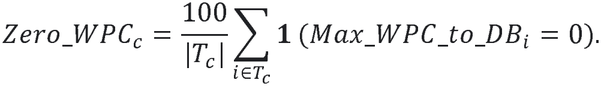

When *Zero_WPC*_*c*_ ≥ 80%, ACVirus forces Anchor_Rank and Anchor_Taxon to Unclassified.

Let ℒ_*c*_ be the set of database and test nodes in cluster *c* with an available lineage, and let *τ*_*r*_(*l*) denote the taxon of node *l* at rank *r*:

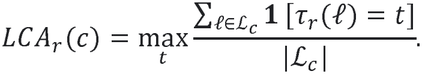

ACVirus searches for the LCA anchor in the order realm, kingdom, phylum, class, order and family, and selects the deepest taxon with *LCA*_*r*_(*c*) ≥ 0.8. LCA_Score is the support proportion at that rank; the search does not extend below family.

To characterize the relationship between a cluster and the reference database, let *E*_*TT,c*_ denote the non-redundant Test–Test edges within the cluster and *E*_*TD,c*_ the Test–DB edges within the cluster:

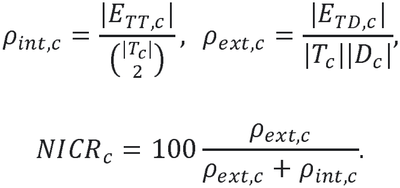

NICR is set to 0 when the denominator is zero. If *D*(*a*_*c*_) denotes all reference nodes in the database that belong to the anchor taxon, then:

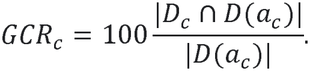

GCR is set to 0 when the anchor is Unclassified or the denominator is zero.

ACVirus also calculates two dimensionless ratios. Let *w*_*TT,c*_ be the mean weight of Test–Test edges within cluster *c* and *w*_*TD,c*_ the ratio of the mean edge weight connecting these test nodes to global database nodes:

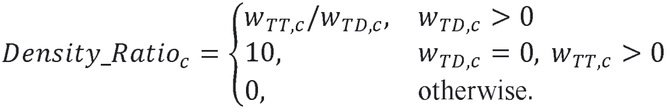

Let *θ*_*child*_(*a*_*c*_) be the mean Min_WPC of the next available child taxon below the anchor; if no child taxon is available, the threshold for the anchor itself is used:

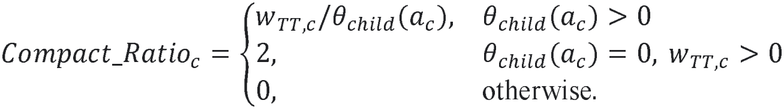

Novelty score calculation. For high-level anchors, from realm to order, we use *w*_*G*_ = *w*_*N*_ = 0.1 and an anchor WPC penalty coefficient *p*_*r*_ = 15. If Anchor_Rank is family, *w*_*G*_ = *w*_*N*_ = 0.6 and *p*_*r*_ = 10. The remaining weights are fixed at *w*_*D*_ = *w*_*C*_ = 5, *w*_*L*_ = 30 and *w*_*Z*_ = 1. The base cluster score is defined as:

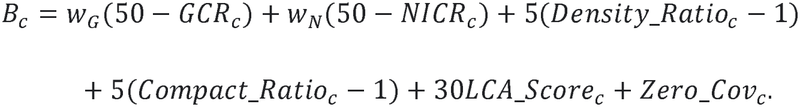

For test genome *i* in cluster *c*, let *M*_*i*_ = *Max_WPC_to_DB*_*i*_ and let the taxon-specific Min_WPC for the anchor be 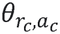. The anchor WPC penalty is defined as:

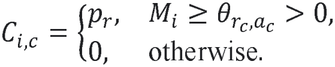

Let *H*_*i*_ = 1 if genome *i* is classified as High-confidence at all evaluated taxonomic ranks and *H*_*i*_ = 0 otherwise. The final Novelty score is:

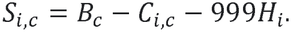

Here, *C*_*i,c*_ lowers the score of a genome that reaches the Min_WPC threshold of the anchor taxon; −999*H*_*i*_ is an independent forced correction that assigns genomes classified as High-confidence at all evaluated ranks to Known/related. If Anchor_Taxon is Unclassified, the code does not evaluate the above formula and directly sets *S*_*i,c*_ =100. Novelty score is not truncated to 0-100. Finally, *S*_*i,c*_ ≥ 60, 30 ≤ *S*_*i,c*_ < 60 and *S*_*i,c*_ < 30 correspond to High-confidence novel, Putative novel and Known/related, respectively; the final parameter choices are described in Supplementary Note 3.

### Candidate submodules of ACVirus

The findORF submodule screens identified clusters for candidate feature ORFs and cross-cluster HGT ORFs. It uses the result files from “Classify” and “Identify” and retains complete ORFs marked *partial*= 00 by Prodigal. When two complete ORFs have reciprocal alignments, and the lower identity in the two directions is at least 30% with the lower query coverage at least 50%, a reciprocal ORF edge is created. These edges are linked into ORF families using a disjoint-set algorithm, and the longest complete amino-acid ORF in each family is used as the representative. Candidate feature ORFs must occur in a cluster containing at least three contigs, have a contig carriage rate of at least 80% within that cluster, and have an anchored-reference hit rate no higher than 10%. Candidate cross-cluster HGT ORFs require both clusters to contain at least three contigs, a family carriage rate of at least 80% in the source cluster, an anchored-reference hit rate no higher than 10% in the target cluster, and at least one directly reciprocal ORF pair. Finally, when the target and source clusters each contain at least three consecutively numbered ORFs, the program merges them into a contiguous HGT ORF set. These outputs represent computational candidate signals only and are not equivalent to horizontal gene-transfer events confirmed by functional annotation, breakpoint detection, phylogenetic analysis or genome synteny.

The Tree submodule of ACVirus was used to construct phylogenies and compare genome organization. All genomes were aligned with MAFFT^65^ (--auto), alignment regions were trimmed with trimAl^66^ (-gt 0.8, -st 0.005, -cons 60), and maximum-likelihood trees were inferred with the model-selection mode of IQ-TREE^67^ (-m MFP). Node support was calculated with the -B parameter using 1,000 replicates by default. For genome comparisons, ORFs were first predicted with Prodigal in metagenome mode (-p meta), followed by BLASTp searches using a DIAMOND protein database with a significance threshold of *E*= 1 × 10^-5^. Genome links were retained only for protein alignments between different genomes that were adjacent in the phylogenetic-tree order; the default requirements were amino-acid identity of at least 20% and bidirectional coverage of at least 0.50. For each protein pair, the alignment with the highest bitscore was retained. Within each pair of adjacent genomes, a greedy strategy ordered by bitscore and identity ensured that each protein participated in at most one link. The Draw module reused the network-plotting workflow of PhaGCN_Cluster without substantive modification.

### ICTV VMR-MSL39 known-virus classification benchmark

ICTV^68^ reference genomes are continually updated to reflect changes in virus nomenclature, so the ability of classification methods to accommodate these updates must be assessed. The known-virus benchmark used all 16,210 virus genomes in ICTV VMR-MSL39, with segmented genomes concatenated. ACVirus and the comparison tools were evaluated within the same reference framework. The comparison set included PhaGCN_Cluster, PhaGCN2, geNomad, CAT, VPF-Class, vConTACT3 and VITAP. To ensure a fair and consistent evaluation, each tool used its latest recommended database: PhaGCN_Cluster, PhaGCN2, VITAP and ACVirus used VMR-MSL39; geNomad used genomad_db_v1.7; CAT used 20240422_CAT_nr; and vConTACT3 used its supplied v230 database. Given differences in database coverage and taxonomic resolution, we used partial-rank matching: a classification was considered correct if any of family, subfamily or genus matched the reference. Given VITAP’s strong performance under the partial-rank matching criterion, we further conducted more stringent comparisons between ACVirus and VITAP at the genus and species levels. The evaluation metrics were defined as:

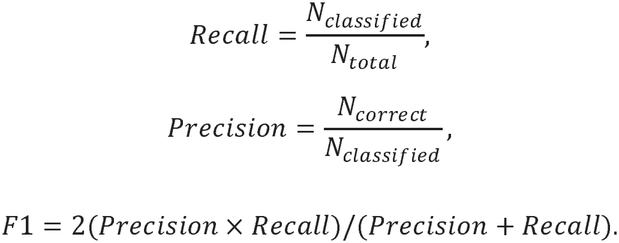

Here, *N*_*classified*_ is the number of genomes assigned at the rank above (ACVirus assignments had to be High-confidence), *N*_*total*_ is the total number of test genomes, and *N*_*correct*_ is the number classified correctly under the matching rule above (ACVirus assignments had to be High-confidence). In Supplementary Table 1, *N*_*classified*_ is the number of genomes with a non-empty, High-confidence assignment at the corresponding rank, *N*_*total*_ is the number of genomes in that taxon in the benchmark table, and *N*_*correct*_ is the number of these High-confidence records whose assignments matched the benchmark. Classification-robustness tests across database versions and mutation gradients are described in Supplementary Note 4.

### *De novo* identification and phylogenetic validation of novel taxa after reference-taxon holdout

Candidate novel taxa were identified using a reference-taxon holdout design. Because segmented sequences from the same taxon can cluster into different clusters, we first excluded 5,264 segmented genomes. All taxa at the realm rank were included as testable units. At other ranks, target taxa were included only if their genome count was less than 40% of the total genome count of their non-empty parental taxon and the number of genomes actually held out exceeded 10. This yielded test and training combinations for 306 taxa. For each target taxon, all reference genomes were removed in turn, the reference background was rebuilt and the held-out genomes were supplied to ACVirus as the test set. Anchor_Accuracy, novelty calls and the number of clusters formed by each taxon were analysed by realm and taxonomic level.

To assess differences among viral realms in candidate novel group identification, we stratified the genus-level reference-taxon holdout results to reduce confounding by holdout rank. The 178 genus-level holdout units comprised 77 *Duplodnaviria*, 22 *Monodnaviria*, 67 *Riboviria* and 4 *Varidnaviria* units; 8 Unassigned units were excluded. Because *Varidnaviria* had few samples and Adnaviria and *Ribozyviria* lacked comparable genus-level units, inferential tests included only the first three realms, totalling 166 taxa. Metrics included Anchor_Accuracy, High-confidence novel, Putative novel and the total candidate novel group proportion defined as their sum. Descriptive proportions for each realm were weighted by the number of genomes actually held out: the metric proportion for each taxon was multiplied by its held-out genome count, summed and divided by the total number of genomes held out from that realm. Statistical tests treated each held-out taxon as an independent observation. Family-level weighted proportions were calculated in the same way, but because the numbers of taxa differed substantially among realms, these results were described directionally without between-group inference. Overall realm differences were tested with two-sided Kruskal-Wallis tests, with Benjamini-Hochberg correction across the four metrics and effect sizes reported as *epsilon*^2^. Pairwise comparisons used two-sided Wilcoxon rank-sum tests with Benjamini-Hochberg correction within each metric.

Finally, we used ViPTree^41^ to phylogenetically validate genus-level taxa that ACVirus separated into multiple clusters and for which the LCA anchor was accurate.

### Classification and novel-virus-group mining in real datasets

For the metagenomic datasets, the Dataset of Oyster Virome (DOV) was the CheckV high-quality virus dataset constructed by Jiang, J. Z. et al.^45^ (Genome Sequence Archive and Genome Warehouse in National Genomics Data Center (NGDC) under BioProject accession code PRJCA007058). Scylla paramamosain dataset (QX) was derived from unpublished Scylla paramamosain sampling data and comprised CheckV high-quality viral genomes. The coral dataset (SH) was constructed from 63 unpublished stony-coral samples and 54 NCBI stony-coral samples and included high-quality viruses identified by CheckV. The two metatranscriptomic datasets were from published data generated by our group, comprising RNA-virus genomes from brine shrimp^46^ (LC; BioProject PRJNA769859 in the NCBI Sequence Read Archive (SRA)) and crustaceans^47^ (JQ; BioProject PRJNA860710 in the NCBI SRA).

### Using ACVirus to provide lineage references for IMG/VR v4

The IMG/VR v4^7^ genome database was downloaded from the JGI genome portal (https://genome.jgi.doe.gov/portal/IMG_VR/IMG_VR.home.html). We used the High-confidence genome information table ‘IMGVR_all_Sequence_information-high_confidence.tsv’ and the corresponding nucleotide genomes in IMG/VR v4 as the test dataset. For each metadata record, UVIG, Taxon_oid and Scaffold_oid were joined with vertical bars; when the coordinate field was non-empty and not ‘whole’, coordinate information was appended to construct a unique nucleotide identifier. This yielded 5,576,197 IMG/VR records, which defined the analysis universe (*N*_*IMGVR*_ =5,576,197). ACVirus used a database built from ICTV VMR-MSL39 to provide lineage references for *N*_*IMGVR*_ (Supplementary Note 5).

## Data availability

The source code for ACVirus is available at https://github.com/xiahaolong/ACVirus and https://anaconda.org/bioconda/acvirus. The lineage resolution of ACVirus for IMG/VR v4 has been deposited at https://zenodo.org/records/23273386.

## Acknowledgements

This study was funded by The Key Realm R&D Program of Guangdong Province (No. 2026B0202160001); The Fundamental Research Funds for the Central Universities (B250201255); The Hainan Provincial Natural Science Foundation of China (324CXTD435); The Taishan Scholars Program; Central Public-interest Scientific Institution Basal Research Fund, CAFS (NO. 2023TD42).

## Author contributions

H.L.X.: methodology, software, validation, formal analysis, data curation, writing–original draft and visualization. W.G.Y.: methodology and software. Y.F.L.: supervision and project administration. S.Z.C.: data curation. Y.Z.: data curation. Q.S.: supervision and conceptualization. X.D.: methodology, writing–review and editing, supervision and funding acquisition. J.Z.J.: conceptualization, methodology, writing–review and editing, supervision, project administration and funding acquisition.

## References

1. Edwards, R. A. & Rohwer, F. Viral metagenomics. Nat. Rev. Microbiol. 3, 504–510 (2005).

2. Neri, U. et al. Expansion of the global RNA virome reveals diverse clades of bacteriophages. Cell 185, 4023–4037.e18 (2022).

3. Zayed, A. A. et al. Cryptic and abundant marine viruses at the evolutionary origins of Earth’s RNA virome. Science 376, 156–162 (2022).

4. Paez-Espino, D. et al. Uncovering Earth’s virome. Nature 536, 425–430 (2016).

5. Gregory, A. C. et al. Marine DNA Viral Macro- and Microdiversity from Pole to Pole. Cell 177, 1109–1123.e14 (2019).

6. Nayfach, S. et al. Metagenomic compendium of 189,680 DNA viruses from the human gut microbiome. Nat. Microbiol. 6, 960–970 (2021).

7. Camargo, A. P. et al. IMG/VR v4: an expanded database of uncultivated virus genomes within a framework of extensive functional, taxonomic, and ecological metadata. Nucleic Acids Res. 51, D733–D743 (2022).

8. Camarillo-Guerrero, L. F., Almeida, A., Rangel-Pineros, G., Finn, R. D. & Lawley, T. D. Massive expansion of human gut bacteriophage diversity. Cell 184, 1098–1109.e9 (2021).

9. Gregory, A. C. et al. The Gut Virome Database Reveals Age-Dependent Patterns of Virome Diversity in the Human Gut. Cell Host Microbe 28, 724–740.e8 (2020).

10. Breitbart, M., Bonnain, C., Malki, K. & Sawaya, N. A. Phage puppet masters of the marine microbial realm. Nat. Microbiol. 3, 754–766 (2018).

11. Dion, M. B., Oechslin, F. & Moineau, S. Phage diversity, genomics and phylogeny. Nat. Rev. Microbiol. 18, 125–138 (2020).

12. Dominguez-Huerta, G. et al. Diversity and ecological footprint of Global Ocean RNA viruses. Science 376, 1202–1208 (2022).

13. Graham, E. B. et al. A global atlas of soil viruses reveals unexplored biodiversity and potential biogeochemical impacts. Nat. Microbiol. 9, 1873–1883 (2024).

14. Shi, M. et al. Redefining the invertebrate RNA virosphere. Nature 540, 539–543 (2016).

15. Wolf, Y. I. et al. Doubling of the known set of RNA viruses by metagenomic analysis of an aquatic virome. Nat. Microbiol. 5, 1262–1270 (2020).

16. Hug, L. A. et al. A new view of the tree of life. Nat. Microbiol. 1, 16048 (2016).

17. Santiago-Rodriguez, T. M. & Hollister, E. B. Unraveling the viral dark matter through viral metagenomics. Front. Immunol. 13, 1005107 (2022).

18. Krishnamurthy, S. R. & Wang, D. Origins and challenges of viral dark matter. Virus Res. 239, 136–142 (2017).

19. Liang, G. & Bushman, F. D. The human virome: assembly, composition and host interactions. Nat. Rev. Microbiol. 19, 514–527 (2021).

20. Shkoporov, A. N. et al. The Human Gut Virome Is Highly Diverse, Stable, and Individual Specific. Cell Host Microbe 26, 527–541.e5 (2019).

21. Dutilh, B. E. et al. Perspective on taxonomic classification of uncultivated viruses. Curr. Opin. Virol. 51, 207–215 (2021).

22. Roux, S. et al. Minimum Information about an Uncultivated Virus Genome (MIUViG). Nat. Biotechnol. 37, 29–37 (2019).

23. Moraru, C., Varsani, A. & Kropinski, A. M. VIRIDIC—A Novel Tool to Calculate the Intergenomic Similarities of Prokaryote-Infecting Viruses. Viruses 12, 1268 (2020).

24. Zielezinski, A. et al. Ultrafast and accurate sequence alignment and clustering of viral genomes. Nat. Methods 22, 1191–1194 (2025).

25. von Meijenfeldt, F. A. B., Arkhipova, K., Cambuy, D. D., Coutinho, F. H. & Dutilh, B. E. Robust taxonomic classification of uncharted microbial sequences and bins with CAT and BAT. Genome Biol. 20, 217 (2019).

26. Pons, J. C. et al. VPF-Class: taxonomic assignment and host prediction of uncultivated viruses based on viral protein families. Bioinformatics 37, 1805–1813 (2021).

27. Camargo, A. P. et al. Identification of mobile genetic elements with geNomad. Nat. Biotechnol. 42, 1303–1312 (2023).

28. Bin Jang, H. et al. Taxonomic assignment of uncultivated prokaryotic virus genomes is enabled by gene-sharing networks. Nat. Biotechnol. 37, 632–639 (2019).

29. Bolduc, B. et al. Machine learning enables scalable and systematic hierarchical virus taxonomy. Nat. Biotechnol. https://doi.org/10.1038/s41587-025-02946-9 (2025) doi:10.1038/s41587-025-02946-9.

30. Bolduc, B. et al. vConTACT: an iVirus tool to classify double-stranded DNA viruses that infect Archaea and Bacteria. PeerJ 5, e3243 (2017).

31. Zheng, K. et al. VITAP: a high precision tool for DNA and RNA viral classification based on meta-omic data. Nat. Commun. 16, 2226 (2025).

32. Xia, H.-L. et al. PhaGCN_Cluster: A Scalable and Robust Framework for Automated Classification and Discovery of Viral Dark Matter from Metagenomes. Interdiscip. Sci. Comput. Life Sci. https://doi.org/10.1007/s12539-026-00820-z (2026) doi:10.1007/s12539-026-00820-z.

33. Jiang, J.-Z. et al. Virus classification for viral genomic fragments using PhaGCN2. Brief. Bioinform. 24, bbac505 (2022).

34. Shang, J., Jiang, J. & Sun, Y. Bacteriophage classification for assembled contigs using graph convolutional network. Bioinformatics 37, i25–i33 (2021).

35. Koonin, E. V. et al. Global Organization and Proposed Megataxonomy of the Virus World. Microbiol. Mol. Biol. Rev. 84, e00061–19 (2020).

36. Soucy, S. M., Huang, J. & Gogarten, J. P. Horizontal gene transfer: building the web of life. Nat. Rev. Genet. 16, 472–482 (2015).

37. Koonin, E. V., Dolja, V. V. & Krupovic, M. The logic of virus evolution. Cell Host Microbe 30, 917–929 (2022).

38. Li, J. et al. VirNucPro: an identifier for the identification of viral short sequences using six-frame translation and large language models. Brief. Bioinform. 26, bbaf224 (2025).

39. Wright, B. W., Molloy, M. P. & Jaschke, P. R. Overlapping genes in natural and engineered genomes. Nat. Rev. Genet. 23, 154–168 (2021).

40. Traag, V. A., Waltman, L. & van Eck, N. J. From Louvain to Leiden: guaranteeing well-connected communities. Sci. Rep. 9, 5233 (2019).

41. Nishimura, Y. et al. ViPTree: the viral proteomic tree server. Bioinformatics 33, 2379–2380 (2017).

42. Green, J. C. et al. Further genomic characterization of pineapple mealybug wilt-associated viruses using high-throughput sequencing. Trop. Plant Pathol. 45, 64–72 (2020).

43. O’Connell, L. M., Buttimer, C., Bottacini, F., Coffey, A. & O’Mahony, J. M. Identification of novel genera and subcluster classifications for mycobacteriophages. Microbiome Res. Rep. 2, 21 (2023).

44. Harrison, R. L. et al. The Complete Genome Sequence of a Second Distinct Betabaculovirus from the True Armyworm, Mythimna unipuncta. PLOS ONE 12, e0170510 (2017).

45. Jiang, J.-Z. et al. A remarkably diverse and well-organized virus community in a filter-feeding oyster. Microbiome 11, 2 (2023).

46. Dong, X. et al. Diversity and connectedness of brine shrimp viruses in global hypersaline ecosystems. Sci. China Life Sci. 67, 188–203 (2024).

47. Dong, X. et al. Enormous diversity of RNA viruses in economic crustaceans. mSystems 9, e01016–24 (2024).

48. Rohwer, F. & Edwards, R. The Phage Proteomic Tree: a Genome-Based Taxonomy for Phage. J. Bacteriol. 184, 4529–4535 (2002).

49. Nayfach, S. et al. CheckV assesses the quality and completeness of metagenome-assembled viral genomes. Nat. Biotechnol. 39, 578–585 (2021).

50. Pedulla, M. L. et al. Origins of Highly Mosaic Mycobacteriophage Genomes. Cell 113, 171–182 (2003).

51. Hatfull, G. F. & Hendrix, R. W. Bacteriophages and their genomes. Curr. Opin. Virol. 1, 298–303 (2011).

52. De Vienne, D. M. Lifemap: Exploring the Entire Tree of Life. PLOS Biol. 14, e2001624 (2016).

53. Schulz, F. et al. Giant virus diversity and host interactions through global metagenomics. Nature 578, 432–436 (2020).

54. Pope, W. H. et al. Whole genome comparison of a large collection of mycobacteriophages reveals a continuum of phage genetic diversity. eLife 4, e06416 (2015).

55. Iranzo, J., Krupovic, M. & Koonin, E. V. The Double-Stranded DNA Virosphere as a Modular Hierarchical Network of Gene Sharing. mBio 7, e00978–16 (2016).

56. King, A. M. Q. et al. Changes to taxonomy and the International Code of Virus Classification and Nomenclature ratified by the International Committee on Taxonomy of Viruses (2018). Arch. Virol. 163, 2601–2631 (2018).

57. Krupovic, M. et al. Bacterial Viruses Subcommittee and Archaeal Viruses Subcommittee of the ICTV: update of taxonomy changes in 2021. Arch. Virol. 166, 3239–3244 (2021).

58. Adriaenssens, E. & Brister, J. R. How to Name and Classify Your Phage: An Informal Guide. Viruses 9, 70 (2017).

59. Nomburg, J. et al. Birth of protein folds and functions in the virome. Nature 633, 710–717 (2024).

60. Yirmiya, E. et al. Structure-guided discovery of viral proteins that inhibit host immunity. Cell 188, 1681–1692.e17 (2025).

61. Dong, X. et al. A Novel Virus of Flaviviridae Associated with Sexual Precocity in Macrobrachium rosenbergii. mSystems 6, e00003–21 (2021).

62. Hyatt, D. et al. Prodigal: prokaryotic gene recognition and translation initiation site identification. BMC Bioinformatics 11, 119 (2010).

63. Buchfink, B., Reuter, K. & Drost, H.-G. Sensitive protein alignments at tree-of-life scale using DIAMOND. Nat. Methods 18, 366–368 (2021).

64. Reichardt, J. & Bornholdt, S. Statistical mechanics of community detection. Phys. Rev. E 74, 016110 (2006).

65. Katoh, K. MAFFT: a novel method for rapid multiple sequence alignment based on fast Fourier transform. Nucleic Acids Res. 30, 3059–3066 (2002).

66. Capella-Gutiérrez, S., Silla-Martínez, J. M. & Gabaldón, T. trimAl: a tool for automated alignment trimming in large-scale phylogenetic analyses. Bioinformatics 25, 1972–1973 (2009).

67. Wong, T. K. F. et al. IQ-TREE 3: phylogenomic inference software using complex evolutionary models. Mol. Biol. Evol. 43, msag117 (2026).

68. Black, E. J. et al. Virus taxonomy: the database of the International Committee on Taxonomy of Viruses. Nucleic Acids Res. 54, D776–D789 (2026).

