## Supplementary Information for "Whole-proteome coverage-weighted homology networks enable traceable viral lineage assignment and candidate novel taxa discovery"

E-mail address: jingzhejiang@hhu.edu.cn

E-mail address: qisu@cuhk.edu.hk

E-mail address: dongxuan@ysfri.ac.cn

**Supplementary Notes**

**Supplementary Note 1. Confidence Level Distribution of ACVirus**

The core reference for ACVirus classification confidence is the taxon-specific Min_WPC. This threshold is calculated within the reference database as the minimum WPC observed between reference nodes belonging to the same taxon at each taxonomic rank. In the reference database, the median Min_WPC values for realm, kingdom and phylum were 0.29%, 0.53% and 0.53%, respectively; the thresholds increased markedly from family/subfamily onwards, and both the median and interquartile range at the species level reached 100% (Supplementary Fig. 1a,b). Differences between taxonomic ranks were significant (Kruskal-Wallis^1^, H = 4128.476, d.f. = 10, P < 1 × 10⁻⁴, ${epsilon}^{2}$ = 0.240), as were overall differences between realms (H = 857.502, d.f. = 5, P < 1 × 10⁻⁴, ${epsilon}^{2}$ = 0.052). The large variation in homology conservation across taxonomic ranks and lineages reflects the heterogeneity of virus evolution and explains why a single global threshold cannot maintain consistent classification resolution.

**Supplementary Note 2. Identification and Differentiation of New Clades Among Different Viral Genome Types**

To further resolve differences among viral genome types in novel-group identification, we treated realm as a higher-level proxy for viral genome replication strategy and its characteristic evolutionary rate (Supplementary Fig. 5). After weighting by the number of genomes actually held out, the proportions of candidate novel groups, defined as the sum of High-confidence novel and Putative novel, were 96.0%, 98.1% and 98.4% for *Duplodnaviria*, *Monodnaviria* and *Riboviria*, respectively; the overall difference was significant (Kruskal-Wallis H = 11.441, d.f. = 2, BH-adjusted P = 0.0044, ${epsilon}^{2}$ = 0.058; Supplementary Fig. 5a). Known/related proportions were 4.0%, 1.6% and 1.4% for *Duplodnaviria*, *Monodnaviria* and *Riboviria*, respectively (Fig. 3b). The proportions classified as High-confidence novel were 81.1%, 41.1% and 48.6% for *Duplodnaviria*, *Monodnaviria* and *Riboviria*, respectively, and those classified as Putative novel were 14.9%, 57.1% and 49.9%; both novelty-confidence classes showed significant differentiation among realms (H = 44.568 and 44.060, d.f. = 2, BH-adjusted P = 5.42 × 10⁻¹⁰ for both, ${epsilon}^{2}$ = 0.261 and 0.258, respectively; Supplementary Fig. 5b,c). By contrast, weighted Anchor_Accuracy values for the three realms were 98.5%, 89.9% and 97.9%, with no significant overall difference (H = 3.222, d.f. = 2, BH-adjusted P = 0.1997, ${epsilon}^{2}$ = 0.0075; Supplementary Fig. 5d), indicating that realm-level differences in novelty assignment were not primarily explained by differences in recovery of the parental anchor. The family-level analysis showed the same direction: candidate novel group proportions were 100.0%, 98.8% and 91.0% for *Duplodnaviria*, *Monodnaviria* and *Riboviria*, respectively, with High-confidence novel accounting for 98.7%, 83.9% and 74.9% (Fig. 3b). This result parallels the differences in "Classify" robustness among realms under the same mutation pressure: at 80% genome similarity, the F1-scores for *Duplodnaviria* and *Riboviria* were 0.874 and 0.271, respectively (Fig. 2f and Supplementary Fig. 3e,f). Overall, realm-associated differences in genome replication and evolutionary heterogeneity affect both the overall detection of candidate novel groups and their confidence stratification.

**Supplementary Note 3. Parameter selection for candidate novel groups**

Unlike the strategy used by ViralCC^2^ to construct viral metagenome-assembled genomes (vMAGs), this study seeks to generate multiple biologically meaningful clusters within the same Anchor_Taxon by using relatively high clustering resolution. Because excessive resolution can over-split groups, the second clustering stage uses the default resolution of 1 to reduce the influence of singletons on the final output. To determine the resolution for the first clustering stage, we used a database constructed from ICTV VMR-MSL39 and tested genomes newly added in VMR-MSL40. Following the resolution range used by ViralCC, we set the first-stage resolution to 1, 5, 10, 15, 20, 25, 30, 35, 40, 45 or 50 and performed a sensitivity analysis.

Resolution was selected according to whether the clustering results recapitulated the official lineage corresponding to the Anchor_Taxon and its downstream structure while avoiding over-splitting. Evaluation metrics included Anchor_Taxon accuracy, the number of first-stage high-resolution clusters, the final number of clusters after both stages, the purity of non-empty child and grandchild taxonomic ranks, and the proportion of cluster genomes accounted for by the corresponding official taxon (Supplementary Table 9). Family: *Autographiviridae* in VMR-MSL39 was elevated to order: *Autographivirales* after the genomes newly added in VMR-MSL40 were included; these were treated as equivalent and assigned to the non-new-taxon group when Anchor_Taxon accuracy was calculated. $Purity$ measures the proportion of taxonomically annotated genomes within a Cluster that belong to its most abundant official taxon, whereas $Proportion$ measures the proportion of genomes belonging to the corresponding official taxon that are contained within the Cluster. The formulas are:

$$Purity=\frac{N_{cluster, dominant}}{N_{cluster, classified}}\times100\%$$

$$Proportion=\frac{N_{cluster, official taxon}}{N_{official taxon}}\times100\%$$

Here, $N_{cluster, dominant}$ is the number of genomes belonging to the most abundant official taxon in a cluster; $N_{cluster, classified}$ is the total number of genomes in the cluster with an annotation at that taxonomic rank; $N_{cluster, official taxon}$ is the number of genomes in the cluster belonging to the corresponding official taxon; and $N_{official taxon}$ is the total number of genomes in the dataset belonging to that official taxon.

Low resolution obscured downstream structure within Anchor_Taxon, whereas higher resolution increased purity but produced more clusters and reduced Proportion. This trade-off supported a first-stage resolution of 10 (Supplementary Table 10). After fixing the clustering resolution, we used a two-stage sensitivity analysis to determine the scoring parameters and candidate-level boundaries. In the first stage, cluster membership and anchors were fixed, and the genomes newly added in VMR-MSL40 were divided into a new-taxon group (728 genomes) and a non-new-taxon group (1,105 genomes).

In the first stage, $S_{i,c}=30$ was used to separate Known from Novel, without distinguishing the two Novel confidence levels. Parameter configurations jointly considered reference association, network structure and anchor taxonomic rank. Higher-level taxa cover broader taxonomic ranges, and the size and composition of their reference sets may affect association metrics, particularly ${GCR}_{c}$, whose denominator is the total number of reference genomes in the corresponding taxon. We therefore compared rank-specific and uniform weights, and, when WPC reached the threshold of the corresponding taxon, compared settings that imposed a stronger penalty at higher ranks with settings using a uniform penalty. For $w_{G}$ and $w_{N}$, we scanned around the high- and low-rank weight combination (0.1, 0.6), scaling both by 0.6, 0.8, 1.0, 1.2 or 1.4; $w_{D}$ and $w_{C}$ were each set to 3, 4, 5, 6 or 7. Each parameter was compared in a one-factor analysis, with two additional controls using association weights $w_{G}=w_{N}=0.6$ or an anchor WPC penalty coefficient $p_{r}=10$, yielding 19 configurations. Within ±20% of the scan centre, Known/Novel calls changed by no more than 8 genomes, representing 0.48% of newly added genomes. Reducing $w_{G}$ to 0.6 times the scan-centre value changed 122 genome calls, 103 of them in the new-taxon group, indicating that excessive attenuation of this term markedly shrank the candidate set. Using $w_{G}=w_{N}=0.6$ or $p_{r}=10$ changed 118 and 96 calls, respectively; the proportion of genomes classified as novel in the non-new-taxon group increased from 85.70% to 94.3% and 93.94%, respectively. These results supported the rank-specific weights and penalties defined above (Supplementary Table 11).

In the second stage, scoring parameters and the 30-point candidate-identification lower bound were fixed, and the High-confidence boundary was scanned from 30 to 100 in steps of 5. The Novelty score distributions of newly added genomes overlapped between the new-taxon and non-new-taxon groups rather than forming separate intervals, so we used graded calls to distinguish the strength of score support for candidates (Supplementary Fig. 10a). Putative novel was assigned to genomes that reached the candidate-identification lower bound but not the High-confidence requirement, because the number and composition of test genomes may affect network structure and reference associations. At a High-confidence boundary of 60, the proportions of High-confidence novel genomes in the new-taxon group, non-new-taxon group and overall were 52.06%, 17.74% and 31.37%, respectively. Relative to the boundary of 55, a boundary of 60 assigned 72 genomes to Putative novel; increasing it to 65 assigned a further 128 genomes to Putative novel, including 121 from the non-new-taxon group. We adopted 60 as an operational boundary balancing stricter score support against reassignment of candidates to Putative novel (Supplementary Fig. 10b,c).

**Supplementary Note 4. Classification robustness across database versions and mutation gradients**

To assess classification stability across database versions, we constructed reference databases for PhaGCN_Cluster, PhaGCN2, VITAP and ACVirus from ICTV VMR-MSL37. We evaluated these tools against VMR-MSL39 genomes, including genomes shared between releases, using the matching strategy and metrics described above. In the ACVirus database classification table, VMR-MSL39 contained 19,953 reference records versus 15,233 in VMR-MSL37, an increase of 30.99%; the number of species increased from 10,249 to 14,549 (41.96%). The numbers of family and genus names increased from 232 and 2,604 to 313 and 3,519, respectively. Alongside the expansion of reference records, taxonomic names and assignments were revised. Among 14,926 entries uniquely paired by GenBank accession, 8,084 (54.16%) changed at the species level, and 2,592 (17.37%) changed above species, with overlap between these categories. Major changes included the transfer of *Ellioviricetes* to *Bunyaviricetes*, redistribution of records formerly in *Bunyavirales* to *Elliovirales* and *Hareavirales*, and renaming *Herpesviridae* as *Orthoherpesviridae*.

Viral fragments with low similarity to known viral genomes are common in metagenomic and metatranscriptomic datasets. Using the reference genomes in VMR-MSL39, we generated simulated datasets with different mutation gradients using Mutation-Simulator^3^ and evaluated ACVirus and comparison tools under genome divergence. Four parameter combinations were used to generate mutant genomes, which were aligned to the original genomes with BLAST^4^, yielding mean genome identities of 95%, 90%, 85% and 80%. The parameters were: 95% identity, args -sn 0.01 -in 0.006 -de 0.006 -iv 0.005 -du 0.005 -tl 0.005; 90% identity, args -sn 0.03 -in 0.01 -de 0.01 -iv 0.01 -du 0.01 -tl 0.01; 85% identity, args -sn 0.02 -in 0.02 -de 0.02 -iv 0.02 -du 0.02 -tl 0.02; and 80% identity, args -sn 0.055 -in 0.03 -de 0.03 -iv 0.02 -du 0.02 -tl 0.02. These parameters represent single-nucleotide polymorphism (SNP), insertion, deletion, inversion, duplication and translocation rates, respectively. The matching strategy and evaluation metrics were the same as those in the “ICTV VMR-MSL39 known-virus classification benchmark” section.

**Supplementary Note 5. Specific Statistical Methods for IMGVR v4**

Output rates for “Classify” and “Identify” used $N_{IMGVR}$ as the denominator, as did overall High-confidence and non-Unclassified anchor rates. Overall High-confidence required at least one High-confidence assignment; rank-specific High-confidence required a non-missing taxon and a High-confidence assignment at the specified rank. The numerator of rank-specific exact-match was the number of records for which the ACVirus taxon matched the IMG/VR lineage at the specified rank, and the denominator was the number of IMG/VR genomes with a classification at that rank. Deeper assignment was the proportion of records for which ACVirus provided a deeper-rank assignment while agreeing with the official IMG/VR lineage. Novelty-verdict proportions used records with a verdict as the denominator. Ecological metadata were taken from the IMG/VR ecosystem classification field and split by semicolons into L1, L2, L3 and L4. The focal ecosystems were predefined as the four L3 categories Digestive system, Soil, Freshwater and Marine. The dominant focal ecosystem was the category among these four with the most records in a cluster, and its proportion was calculated as the number of records in that category divided by the complete cluster size.

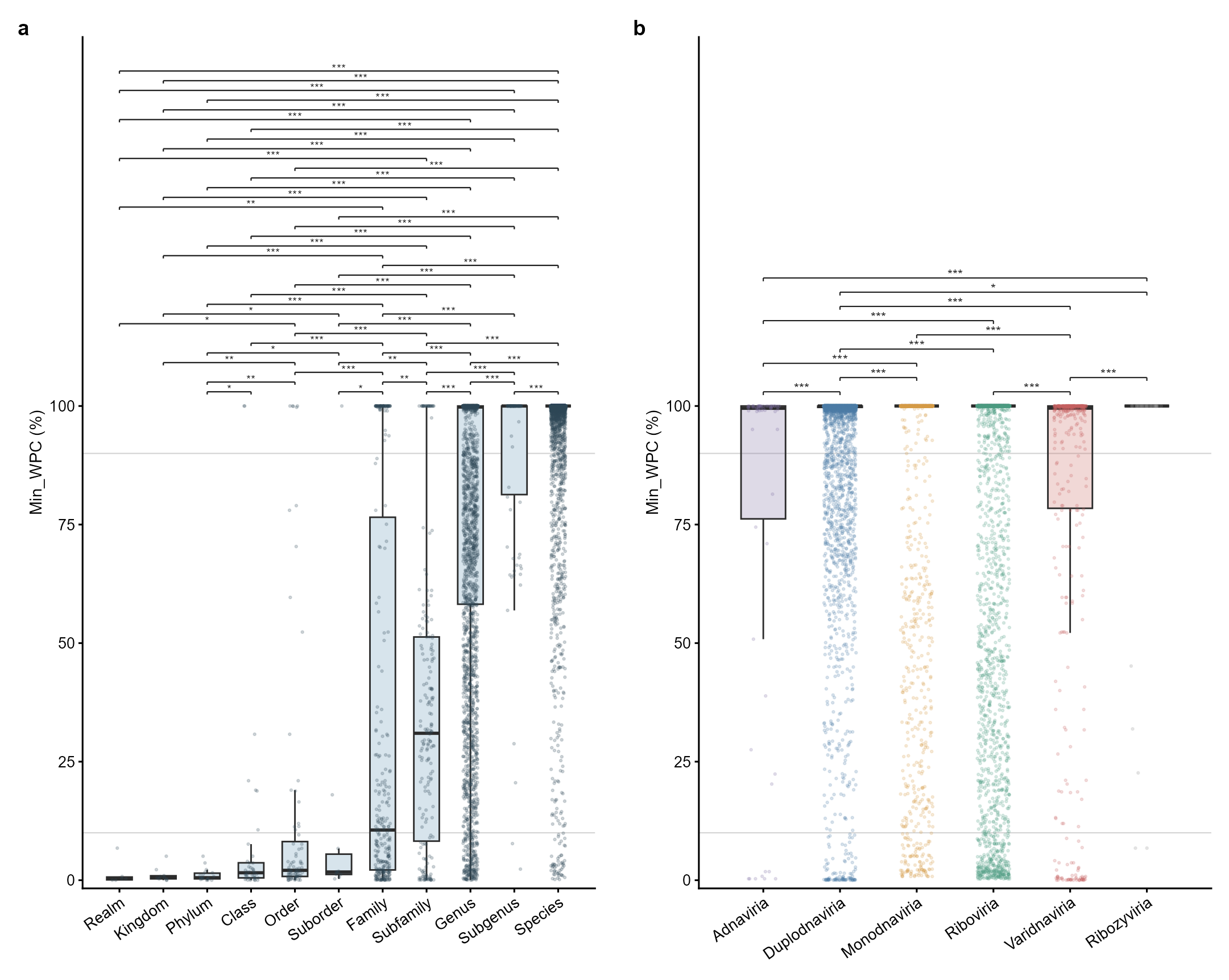

Supplementary Fig. 1 | Distribution of Min_WPC in the ACVirus database. a, grouped by taxonomic rank; b, grouped by realm. Horizontal lines and asterisks indicate pairwise comparisons corrected using BH/FDR^1^; non-significant comparisons are not shown. *P < 0.05, **P < 0.01, ***P < 0.001; ns, P > 0.05.

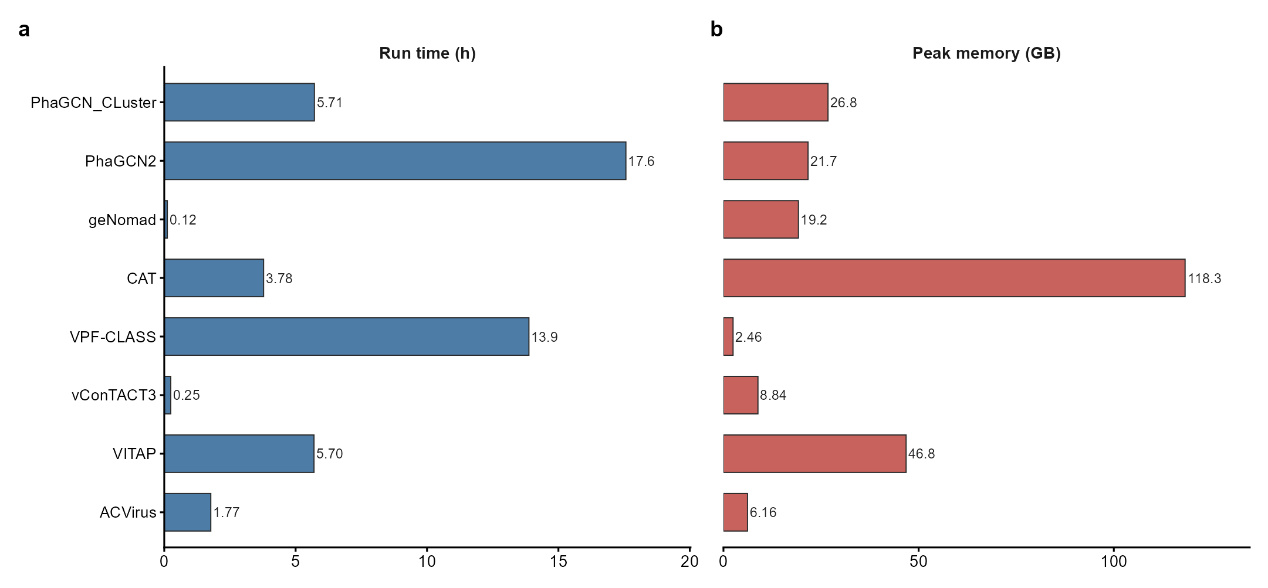

Supplementary Fig. 2 | Runtime and peak memory usage of the evaluated tools. a, runtime for each tool on an AWS inf2.8xlarge instance using 32 threads; b, peak memory usage for each tool on an AWS inf2.8xlarge instance using 32 threads.

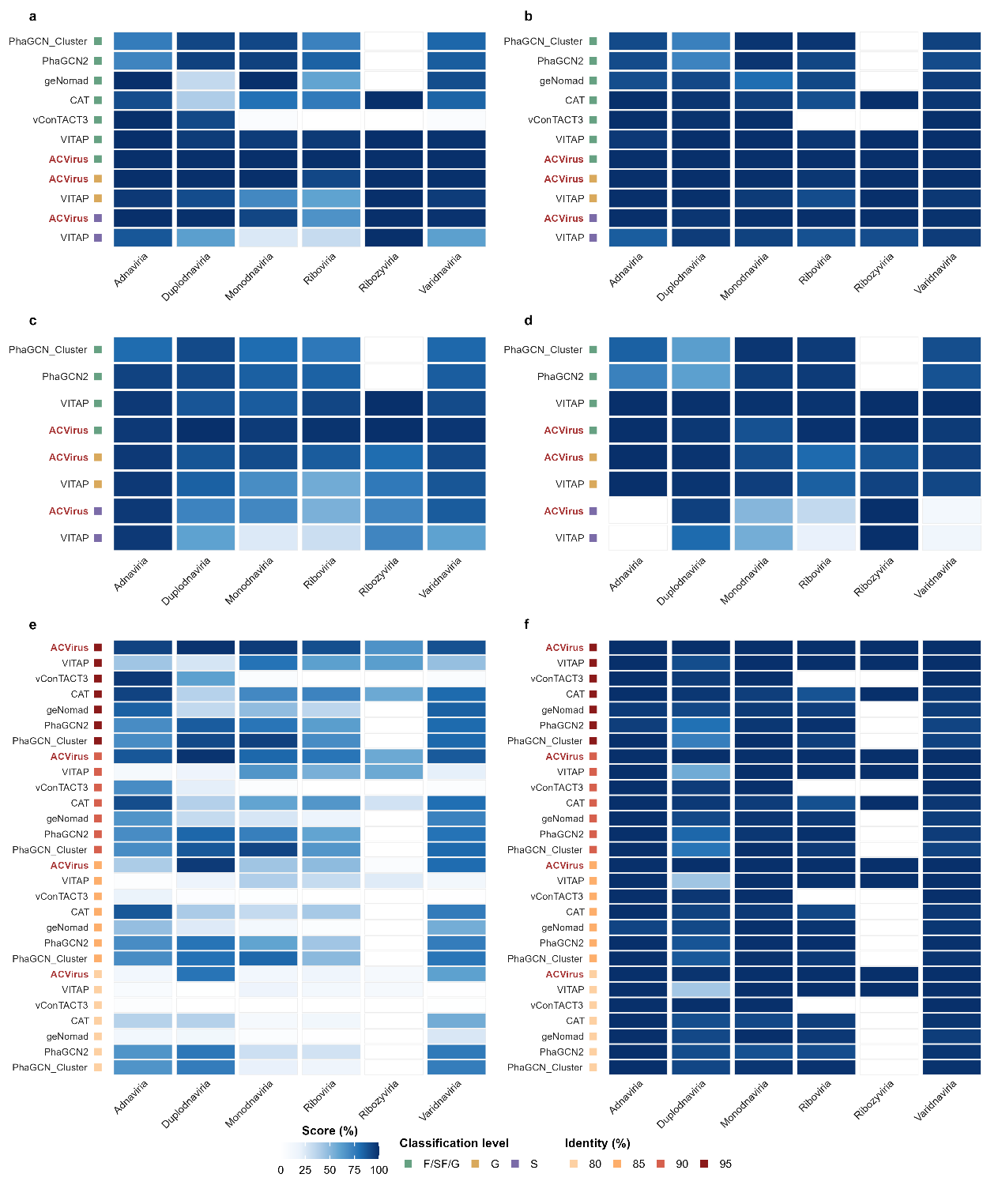

Supplementary Fig. 3 | Recall and Precision for different viral realms under three evaluation conditions. a,b, Recall and Precision in the same-version ICTV VMR-MSL39 benchmark. c,d, Recall and Precision in the cross-version evaluation using VMR-MSL37 as the reference database and all VMR-MSL39 genomes for testing. e,f, Recall and Precision in the simulated datasets with mean genome similarities of 95%, 90%, 85% and 80%. The side colour blocks in a-d indicate the classification level: F/SF/G, combined family/subfamily/genus; G and S, genus and species, respectively. The side colour blocks in e,f indicate the similarity condition.

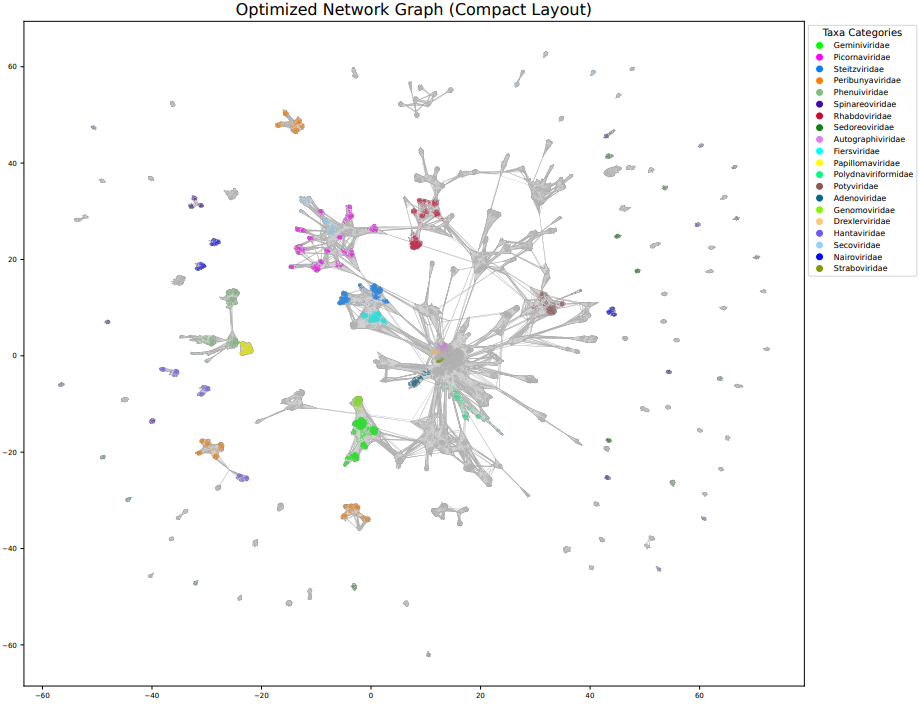

Supplementary Fig. 4 | VMR-MSL39 genome-similarity network. Nodes are coloured by representative viral family.

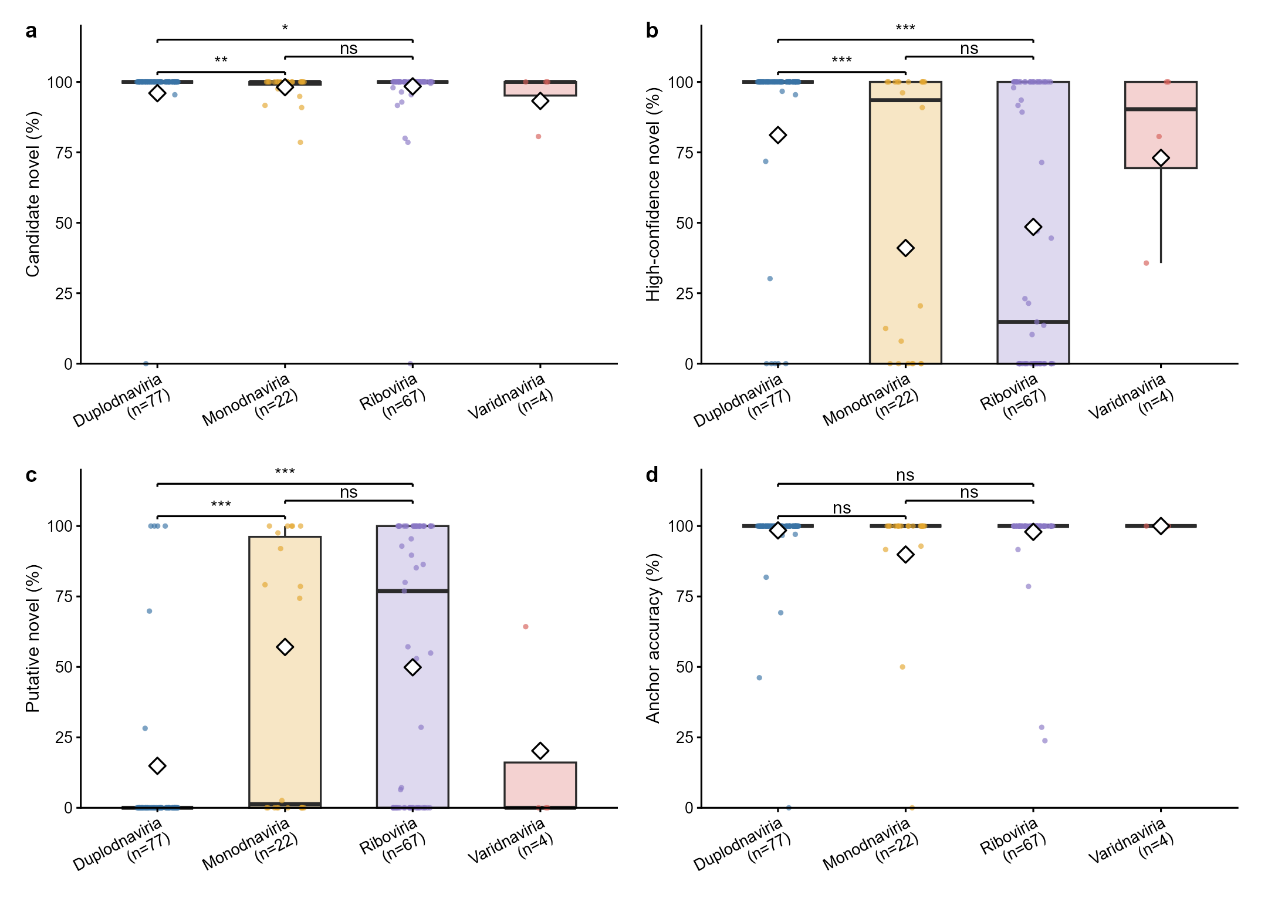

Supplementary Fig. 5 | Realm-specific differentiation in genus-level candidate novel group identification. a, the combined proportion of High-confidence novel and Putative novel, corresponding to the candidate novel group proportion; b, the High-confidence novel proportion; c, the Putative novel proportion; d, LCA Anchor_Accuracy. Each point represents an independent genus-level reference-taxon holdout unit. The centre line denotes the median, the box the interquartile range, and the whiskers extend to 1.5 times the interquartile range. White diamonds denote means weighted by the number of genomes actually held out. *P < 0.05, **P < 0.01, ***P < 0.001; ns, P > 0.05.

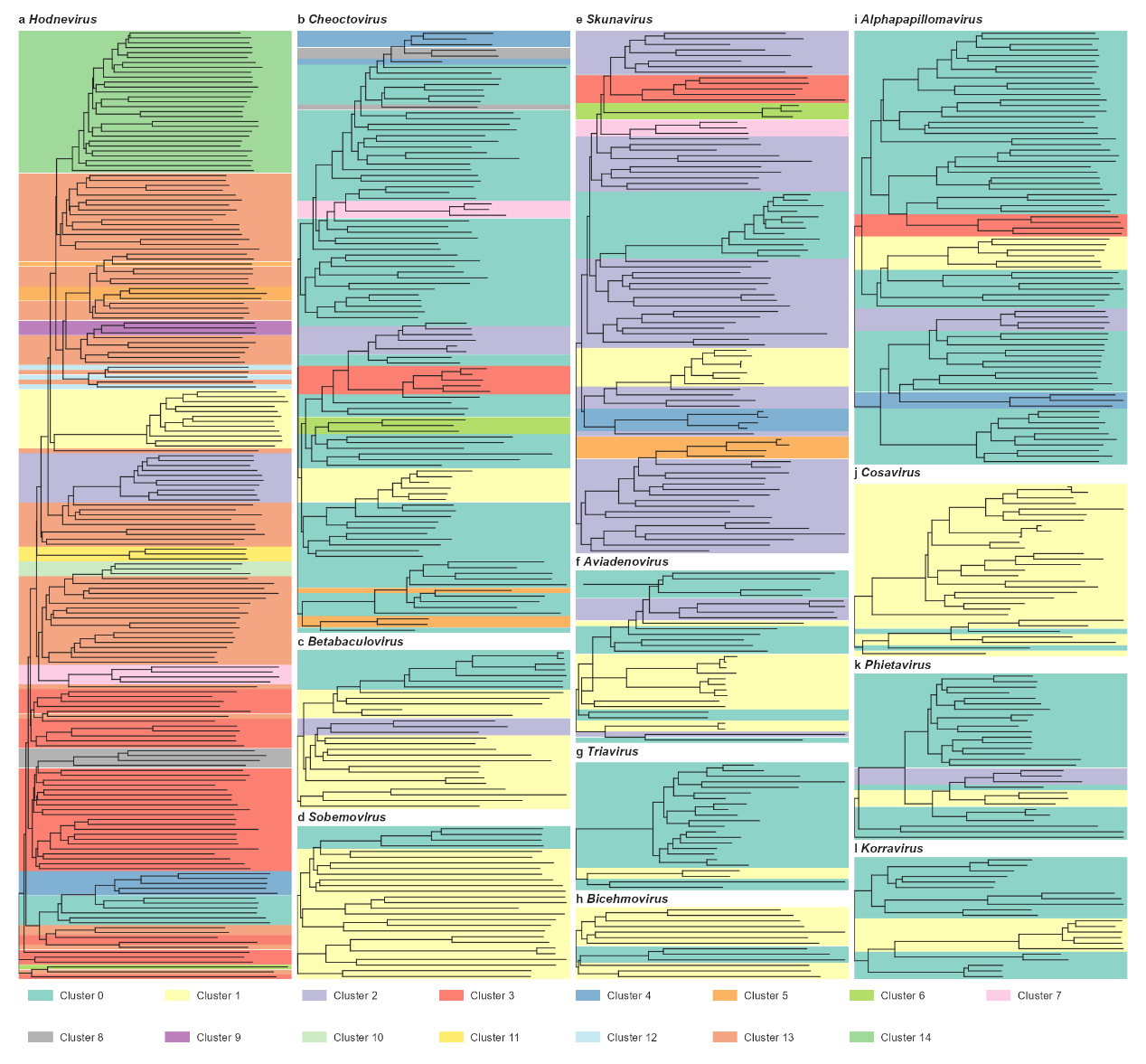

Supplementary Fig. 6 | Phylogenetic validation of 12 genera containing multiple clusters using ViPTree. The phylogenetic tree generated by ViPTree is coloured according to the cluster assignments from ACVirus "Identify".

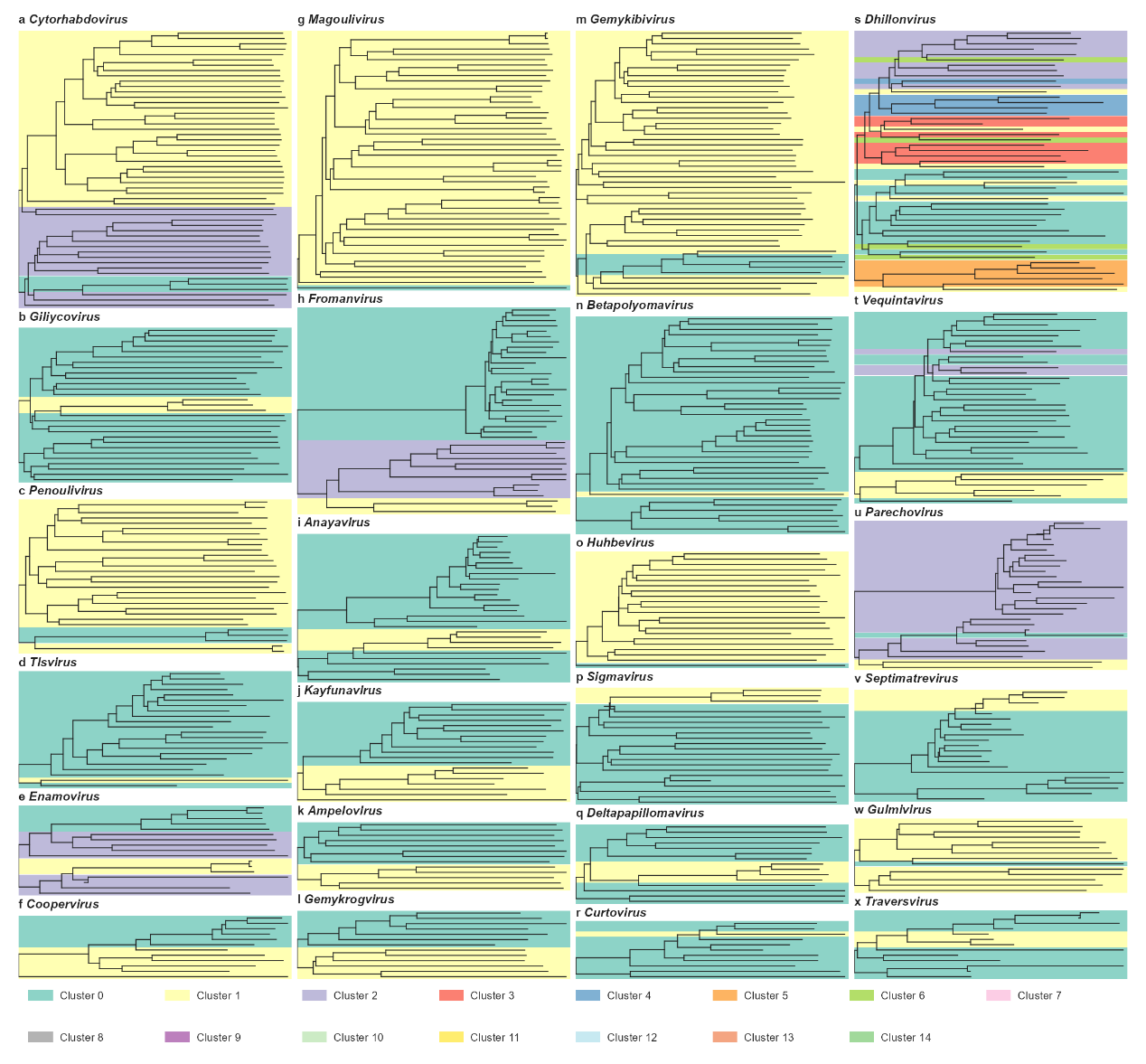

Supplementary Fig. 7 | Phylogenetic validation of 24 genera containing multiple clusters using ViPTree. The phylogenetic tree generated by ViPTree is coloured according to the cluster assignments from ACVirus "Identify".

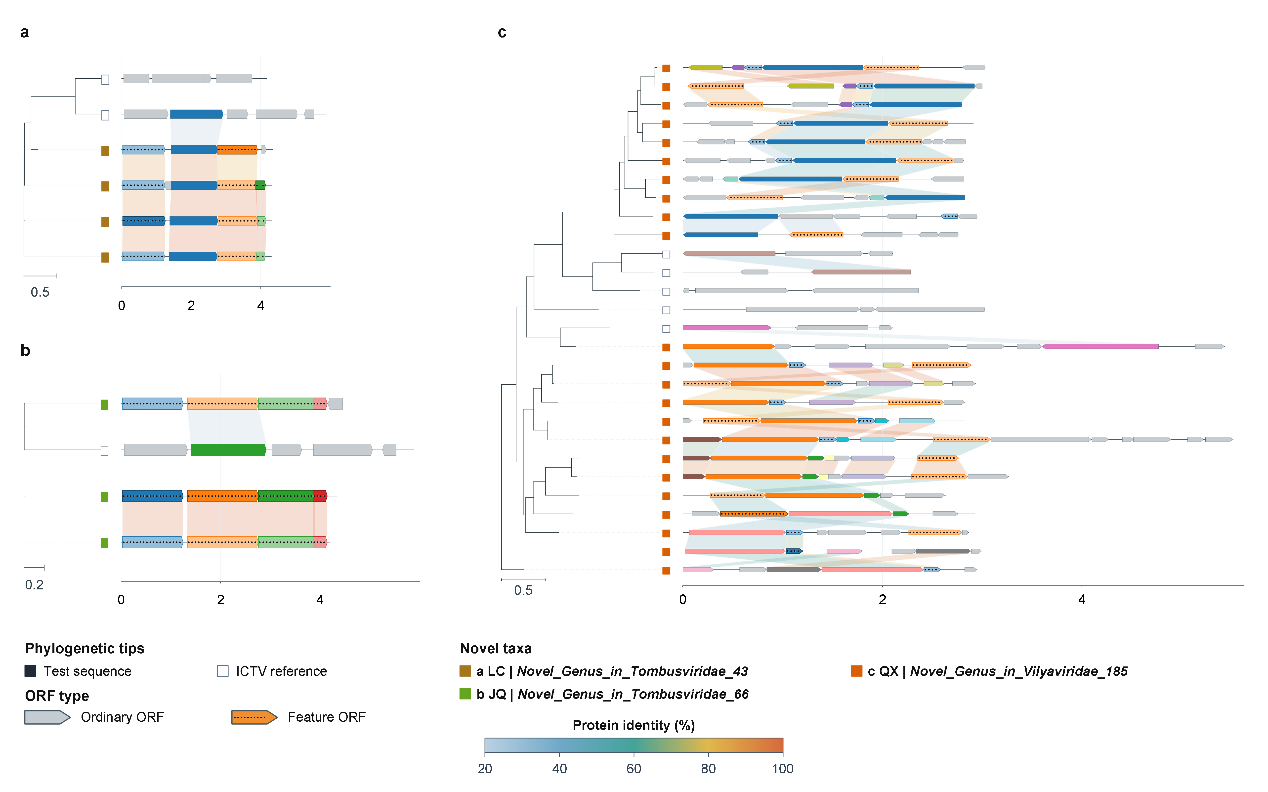

Supplementary Fig. 8 | Phylogenetic trees and comparative genome architectures of three clusters harboring candidate feature ORFs across the five virome datasets (QX, LC^5^ and JQ^6^). In the phylogenetic trees, filled coloured boxes denote test genomes from the corresponding dataset and open boxes denote ICTV reference genomes; colours distinguish clusters. In the genome-structure diagrams, arrows denote ORFs, arrows marked with "..." denote candidate feature ORFs, darker arrows denote representative candidate ORFs, light bands denote homologous relationships between adjacent genomes and colour gradients indicate amino-acid sequence identity (Protein identity, %). Scale bars indicate phylogenetic distance and genome position (kb), respectively.

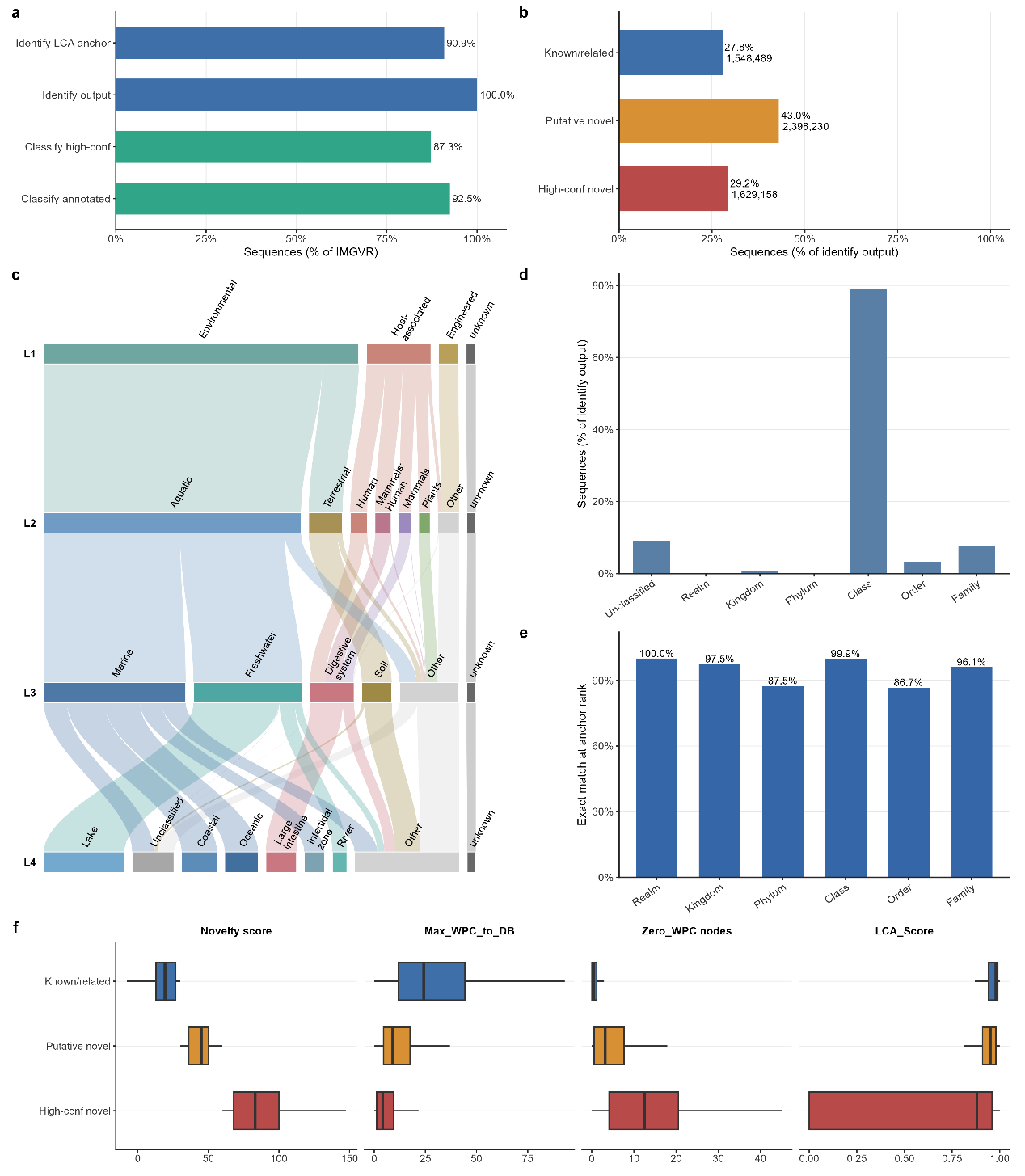

Supplementary Fig. 9 | Network-level "Identify" evidence in IMG/VR v4. a, output coverage of "Classify" and "Identify"; b, overall proportions of the three verdicts; c, ecological source levels, with categories representing less than 3% of the global proportion merged into Other; d, distribution of LCA anchor ranks; e, exact matches between the anchor and official IMG/VR lineages; f, Novelty score, Max_WPC_to_DB, Zero_WPC and LCA_Score for the different verdicts.

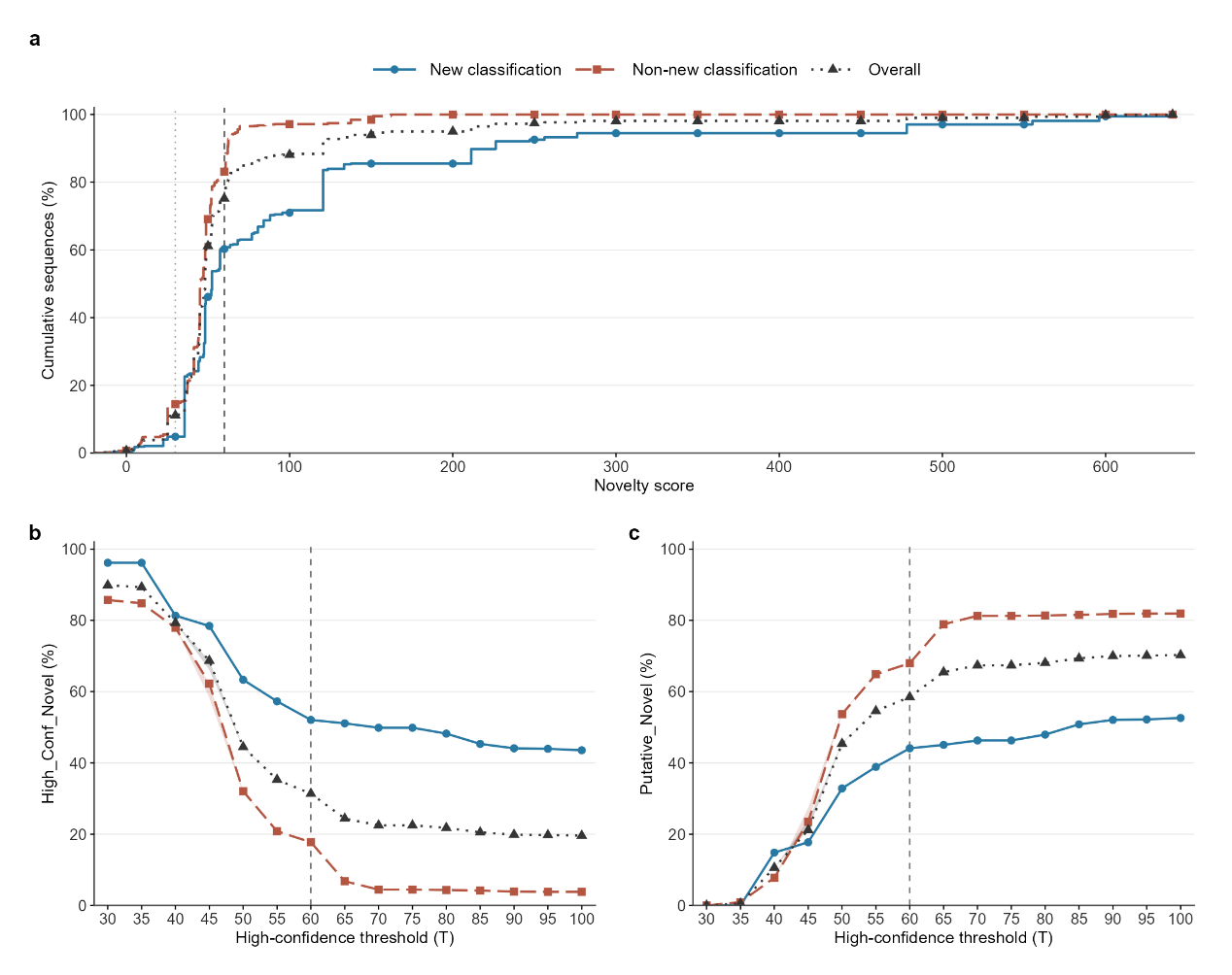

Supplementary Fig. 10 | Score distributions for candidate novel groups and sensitivity analysis of the High-confidence boundary. a, cumulative Novelty score distributions for newly added genomes in the new-taxon group, non-new-taxon group and overall. b, proportion of High-confidence novel sequences within each group as the High-confidence boundary varied from 30 to 100 in steps of 5. c, proportion of Putative novel genomes within each group over the same threshold range. Blue circles, red squares and black triangles denote the new-taxon group, non-new-taxon group and overall, respectively; the grey dotted and dashed lines denote the 30-point candidate-identification lower bound and the final 60-point High-confidence boundary, respectively. Genomes with Anchor_Rank = Unclassified retain the program’s fixed call and are excluded from the score distributions in a but included in the within-group proportions in b and c.

References

1.	Kruskal, W. H. & Wallis, W. A. Use of Ranks in One-Criterion Variance Analysis. *J. Am. Stat. Assoc.* **47**, 583–621 (1952).

2.	Du, Y., Fuhrman, J. A. & Sun, F. ViralCC retrieves complete viral genomes and virus-host pairs from metagenomic Hi-C data. *Nat. Commun.* **14**, 502 (2023).

3.	Kühl, M. A., Stich, B. & Ries, D. C. Mutation-Simulator: fine-grained simulation of random mutations in any genome. *Bioinformatics* **37**, 568–569 (2021).

4.	Camacho, C. *et al.* BLAST+: architecture and applications. *BMC Bioinformatics* **10**, 421 (2009).

5.	Dong, X. *et al.* Diversity and connectedness of brine shrimp viruses in global hypersaline ecosystems. *Sci. China Life Sci.* **67**, 188–203 (2024).

6.	Dong, X. *et al.* Enormous diversity of RNA viruses in economic crustaceans. *mSystems* **9**, e01016-24 (2024).
